# Reusable Biosampler Cartridge for Open-Filter and Closed-Cartridge Environmental DNA Extraction

**DOI:** 10.64898/2026.12.24.776682

**Authors:** Akli Zarouri, Anil Kumar Meher, Abdennour Abbas

## Abstract

Aquatic environmental DNA (eDNA) monitoring depends on reliable filtration, handling, and extraction. Existing workflows involve a trade-off: removable filters permit selection of filter material and pore size but require manual transfer, whereas sealed cartridges reduce handling but usually use fixed filters. We developed a reusable, openable Biosampler cartridge that accommodates replaceable filters and supports either closed-cartridge extraction or open-filter processing. Unlike existing cartridge and open-filter systems, the Biosampler combines filter interchangeability, reuse, and matched open and closed extraction within one cartridge design while maintaining the same filter type, extraction chemistry, silica purification, elution volume, and common carp quantitative polymerase chain reaction assay. Using a 0.45 µm glass-fiber filter and the Environmental DNA Sampling and Experiment Manual, Version 3.0, sequential extraction showed that two guanidine hydrochloride recovery steps recovered residual common carp eDNA representing 29.5% and 39.8% of summed recovery in the closed and open workflows, respectively. These results supported a combined workflow in which lysis, rinse, and residual-recovery fractions were pooled before one silica-column purification. In controlled tank-water samples, closed-cartridge combined extraction recovered significantly more total eDNA than open-filter extraction, 3.42 ± 0.75 versus 2.68 ± 0.73 ng/µL. Target common carp eDNA recovery was higher in the closed workflow, 2.76 × 10⁶ ± 1.33 × 10⁶ versus 2.09 × 10⁶ ± 1.08 × 10⁶ copies/sample, but the difference was not significant. Field-water testing showed low-level target detection after inhibitor removal. Overall, the Biosampler provides a reusable cartridge system for matched open and closed eDNA extraction and residual-eDNA recovery.

## 1. Introduction

Environmental DNA (eDNA) has become an important tool for aquatic biomonitoring because it enables biological targets to be detected in water without directly capturing or observing the organisms. eDNA approaches are now widely used for aquatic invasive species surveillance and biodiversity assessment (Taberlet et al., 2012; Thomsen & Willerslev, 2015). However, reliable eDNA measurements depend not only on the molecular assay, but also on upstream sample-processing steps, including filtration, filter handling, DNA extraction, inhibitor management, and contamination control (Goldberg et al., 2016).

Sample processing remains a major source of variability in eDNA workflows. Filter material, pore size, extraction chemistry, and handling procedures can all influence DNA recovery, taxonomic richness, and detection outcomes (Deiner et al., 2018; Djurhuus et al., 2017). Recent inter-laboratory ring-test work has also shown that extraction protocols can affect target-specific eDNA detection, reinforcing the need for reproducible and standardized workflows (Rodriguez et al., 2025). The eDNA Society has contributed to these efforts by publishing guidelines and experimental protocols for water sampling and eDNA analysis (Minamoto et al., 2021).

Open-filter and sealed-cartridge systems offer different practical advantages for eDNA sampling and extraction (Spens et al., 2017; Takahashi et al., 2020). Open-filter workflows allow users to select the filter material, pore size, and format according to water turbidity, filtration volume, target organism, expected DNA concentration, and sampling conditions (Eichmiller et al., 2016; Kumar et al., 2022; Li et al., 2018; Liu et al., 2024). After filtration and filter removal, reusable holders can be cleaned and used again. However, this flexibility requires direct handling of the filter during removal and transfer, which may increase handling-related variability and opportunities for cross-contamination if strict precautions are not followed (Carim et al., 2016; Laramie et al., 2015; Sepulveda et al., 2020). In contrast, sealed-cartridge systems reduce direct filter manipulation and keep post-filtration processing more contained (Spens et al., 2017; Thomas et al., 2019). Their main limitation is that the filter material and pore size are usually fixed by the cartridge design, and direct access to the filter often requires destructive opening, which prevents the cartridge from being reused (Cruaud et al., 2017; Formel et al., 2021; The eDNA Society, 2025).

Previous work has shown that enclosed or cartridge-based filtration and extraction systems can improve DNA recovery and workflow standardization while reducing direct filter handling (DeHart et al., 2023; Wong et al., 2020). However, directly comparing open-filter and closed-cartridge extraction is difficult when the systems also differ in filter material, reagent volumes, or extraction procedures. Using the same cartridge, filter type, and extraction chemistry for both configurations makes it easier to isolate the effect of the extraction configuration itself. To address this gap, we developed a reusable, openable Biosampler cartridge that supports both open-filter and closed-cartridge extraction within the same device.

In this study, we evaluated the Biosampler cartridge using a 31 mm, 0.45 µm glass-fiber filter and an extraction workflow adapted from the glass-fiber filter protocol described in the *Environmental DNA Sampling and Experiment Manual, Version 3.0* (The eDNA Society, 2025). Although the manual provides separate procedures for glass-fiber filters and Sterivex cartridges, these procedures differ in filter format, lysis configuration, reagent volumes, and DNA-recovery setup. The Biosampler allowed the same glass-fiber filter and extraction chemistry to be used in both open-filter and closed-cartridge configurations. This made it possible to compare the two configurations while keeping the filter type, silica-based purification, elution volume, and quantitative analysis consistent.

The aim of this study was to evaluate the Biosampler as a reusable, openable cartridge for eDNA filtration and extraction. Common carp (*Cyprinus carpio*) tank water was used as a controlled model to compare closed-cartridge and open-filter workflows based on total eDNA recovery and target-specific eDNA quantification. Sequential extraction was then used to determine whether eDNA remained on the glass-fiber filter after the initial lysis and rinse steps. The results from this experiment were used to develop the combined extraction workflow. We expected the additional guanidine hydrochloride recovery steps to recover detectable eDNA that remained on the filter after the first extraction. We also expected the closed-cartridge workflow to recover more eDNA than the open-filter workflow because the filter remained inside the cartridge, reducing direct handling and lysate-transfer steps. Field-water samples were also tested to determine whether the cartridge could be used with a more complex environmental matrix. Because the field experiment was limited in scope, it was treated as an exploratory feasibility test rather than a definitive quantitative comparison of the two workflows.

## 2. Materials and methods

### 2.1. Biosampler cartridge, filter selection, and reuse assessment

The Biosampler cartridge was developed as a reusable, openable device for eDNA filtration and extraction. It was designed in SolidWorks, prototyped using three-dimensional printing, and manufactured as molded polypropylene components by Xometry Inc. (Gaithersburg, MD, USA). The cartridge was designed as separate parts that can be assembled, opened, cleaned, and reused while maintaining proper fit. The final device consists of an adapter, filter holder, filter support mesh, filter stabilizer, and cap (Fig. 1a–c). The upper chamber (chamber 1) holds the filter during reagent contact, whereas the lower chamber (chamber 2) collects the recovered lysate after centrifugation. A silica spin column can be temporarily connected to the cartridge outlet through a cartridge-to-column interface, allowing the lysate–ethanol mixture to flow directly into the spin column during centrifugation before the standard wash and elution steps (Fig. 1c).

Before filtration, the Biosampler cartridge was assembled by placing the filter support mesh in the filter holder, positioning the 31 mm glass-fiber filter on the support mesh, inserting the stabilizer, and connecting the filter holder to the adapter (Fig. S1, Online Resource 1). Example syringe-based, vacuum-assisted, tubing-connected, and centrifugation-based cartridge configurations are shown in Fig. 1e–h. The tubing-connected configuration in Fig. 1g illustrates the cartridge’s potential operational flexibility but was not used in the experiments reported in this study.

**Fig. 1.**
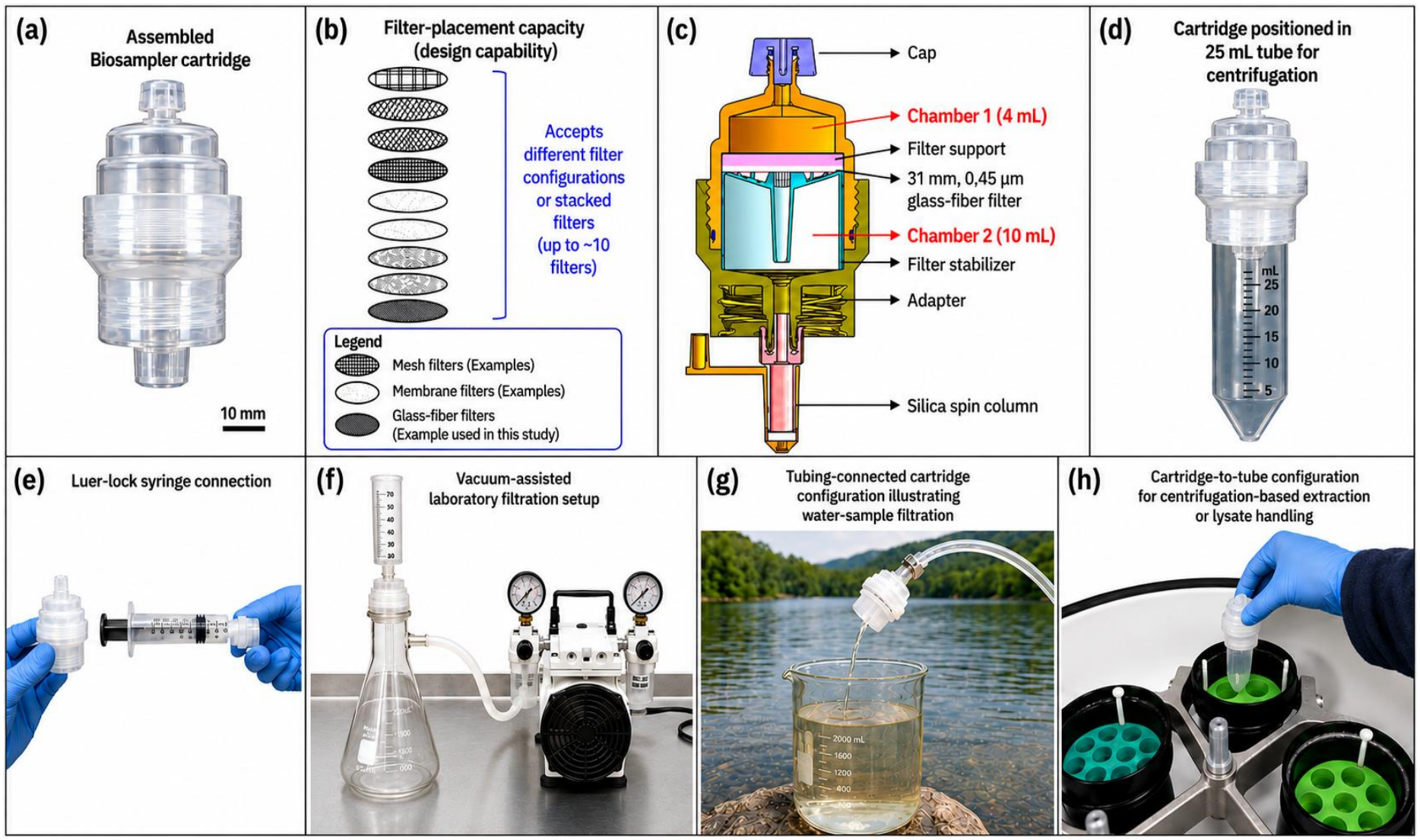
Biosampler cartridge design and example operational configurations. **(a)** Assembled Biosampler cartridge with a 10 mm scale bar. **(b)** Illustrated filter-placement capacity showing compatibility with different mesh, membrane, and glass-fiber filter configurations, including stacked filters; the experiments reported in this study used a single 31 mm, 0.45 µm glass-fiber filter. **(c)** Cross-sectional view showing the cap, chamber 1, filter support, glass-fiber filter, chamber 2, filter stabilizer, adapter, and connected silica spin column. **(d)** Cartridge positioned in a 25 mL tube for centrifugation. **(e)** Luer-lock syringe connection. **(f)** Vacuum-assisted laboratory filtration setup. **(g)** Illustrative tubing-connected cartridge configuration for water-sample filtration; this configuration demonstrates the operational versatility of the cartridge but was not used for the experiments reported in this study. **(h)** Cartridge-to-tube configuration for centrifugation-based extraction or lysate handling

All experiments used a 31 mm, 0.45 µm OMICRON™ glass-fiber filter (catalog no. RS50423; Tisch Scientific), consistent with the glass-fiber workflow described in the *Environmental DNA Sampling and Experiment Manual, Version 3.0* (The eDNA Society, 2025). A Sterivex cartridge was not included as a direct comparator because its filter format, extraction conditions, and reagent-handling procedures differ from those of the tested glass-fiber workflow. Alternative filter materials, pore sizes, and stacked-filter configurations were not evaluated in this study.

Before reuse, the cartridge components were washed with laboratory soap, treated with 10% (v/v) commercial bleach solution for 60 min, thoroughly rinsed with deionized water, dried, and reassembled. This procedure was used as the routine decontamination step between uses. After decontamination, the components were visually inspected for deformation, loss of fit, leakage, or functional failure during assembly and use. Cartridge components were reused throughout the experiments after bleach-based decontamination. The number of reuse cycles for each individual cartridge was not systematically recorded; therefore, routine reuse was assessed through visual inspection, fit, leakage, and functional performance rather than through a predefined cycle-life test.

Autoclave compatibility was evaluated separately as a one-cycle material-stability assessment using six randomly selected components of each manufactured part type at 121 °C and 103 kPa (15 psi) for 20 min. Weight stability was analyzed using paired two-tailed t-tests. Individual before-and-after autoclave weight measurements are provided in Appendix S1, Table S1, and summarized weight-stability statistics are provided in Appendix S2, Table S5 (Online Resource 1). This assessment was intended to evaluate material stability after one autoclave cycle, not to establish repeated-autoclave reuse performance.

### 2.2. Water samples, experimental design, and filtration

Controlled tank water containing common carp (*Cyprinus carpio*) eDNA was obtained from the Minnesota Aquatic Invasive Species Research Center containment laboratory at the University of Minnesota and used as the primary matrix for quantitative comparison. The water was pooled in a 100 L container, mixed continuously with a magnetic stirrer, and filtered through Biosampler cartridges using a peristaltic pump (Cole-Parmer, Vernon Hills, IL, USA). Filtration began within approximately 30 min of water collection, and 1 L was filtered for each replicate. Because all replicates were generated from the same homogenized water pool, they represented independent filtration and extraction replicates rather than independent tanks or biological source samples.

A total of 43 tank-water filtrations were performed. Of these, 40 were included in the tank-water analyses, and three were retained as spare filtrations and were not included in the reported results. The combined extraction experiment included 24 analytical samples, with 12 closed-cartridge and 12 open-filter extractions. The sequential extraction experiment included 16 analytical samples, with eight closed-cartridge and eight open-filter extractions. Six tap-water filtration controls were processed using the same Biosampler cartridges, glass-fiber filters, filtration procedures, and downstream extraction and purification workflow as the analytical samples, except that tap water was filtered instead of tank or lake water. These negative process controls were used to monitor contamination introduced during cartridge handling, filtration, extraction, and purification. The combined and sequential experiments were performed on different days, but all tank-water analytical samples were generated from homogenized tank water, filtered using the same Biosampler cartridge type and filter format, and maintained under the same storage conditions until extraction.

Field-water testing was conducted as an operational feasibility assessment. Surface water was collected in December 2025 from the public access point at McCarrons Lake, Roseville, Minnesota, USA (44.995748° N, 93.108532° W). The water was transported to the laboratory, pooled in a 100 L container, homogenized, and filtered on the day of collection, within approximately 30 min of sampling. Each field-water filtration used 700 mL because flow through the 0.45 µm glass-fiber filter became substantially reduced near this volume under the tested conditions. A total of 33 field-water filtrations were performed. Of these, 32 were extracted and analyzed: eight closed and eight open replicates for combined extraction and eight closed and eight open replicates for sequential extraction. One additional filtration was used only to evaluate cartridge handling and was not included in the qPCR analyses.

Within each experiment, cartridges were randomly assigned to closed-cartridge or open-filter extraction. Closed-cartridge samples were stored with the filter remaining inside the assembled cartridge. For open-filter samples, the cartridge was opened after filtration and the filter was removed and stored separately. All cartridges and recovered filters were stored at −20 °C for one week before extraction. All extractions were performed by the same operator.

### 2.3. Extraction configurations, DNA purification, and inhibitor removal

Closed-cartridge and open-filter extraction were compared using the same Biosampler cartridge design and glass-fiber filter format (Fig. 2). Detailed protocols for the closed-cartridge and open-filter workflows are provided in Appendix S1, Sections S1a and S1b, respectively (Online Resource 1). In the closed-cartridge workflow, the filter remained inside the cartridge throughout lysis, rinsing, and residual eDNA recovery. Buffer AL and Proteinase K were added directly to the upper filter chamber, and the lysate was recovered into the lower chamber by centrifugation. The same cartridge-based procedure was used to recover the Tris–EDTA (TE) rinse and the guanidine hydrochloride residual-recovery fractions. After ethanol addition, a silica spin column was connected to the cartridge outlet, and the lysate–ethanol mixture was passed directly into the column by centrifugation. In the open-filter workflow, the cartridge was opened after filtration, and the filter was removed with clean forceps for external tube-based extraction. Both workflows used the same filter, extraction reagents, silica-membrane purification chemistry, final elution volume, and quantitative polymerase chain reaction (qPCR) assay.

**Fig. 2.**
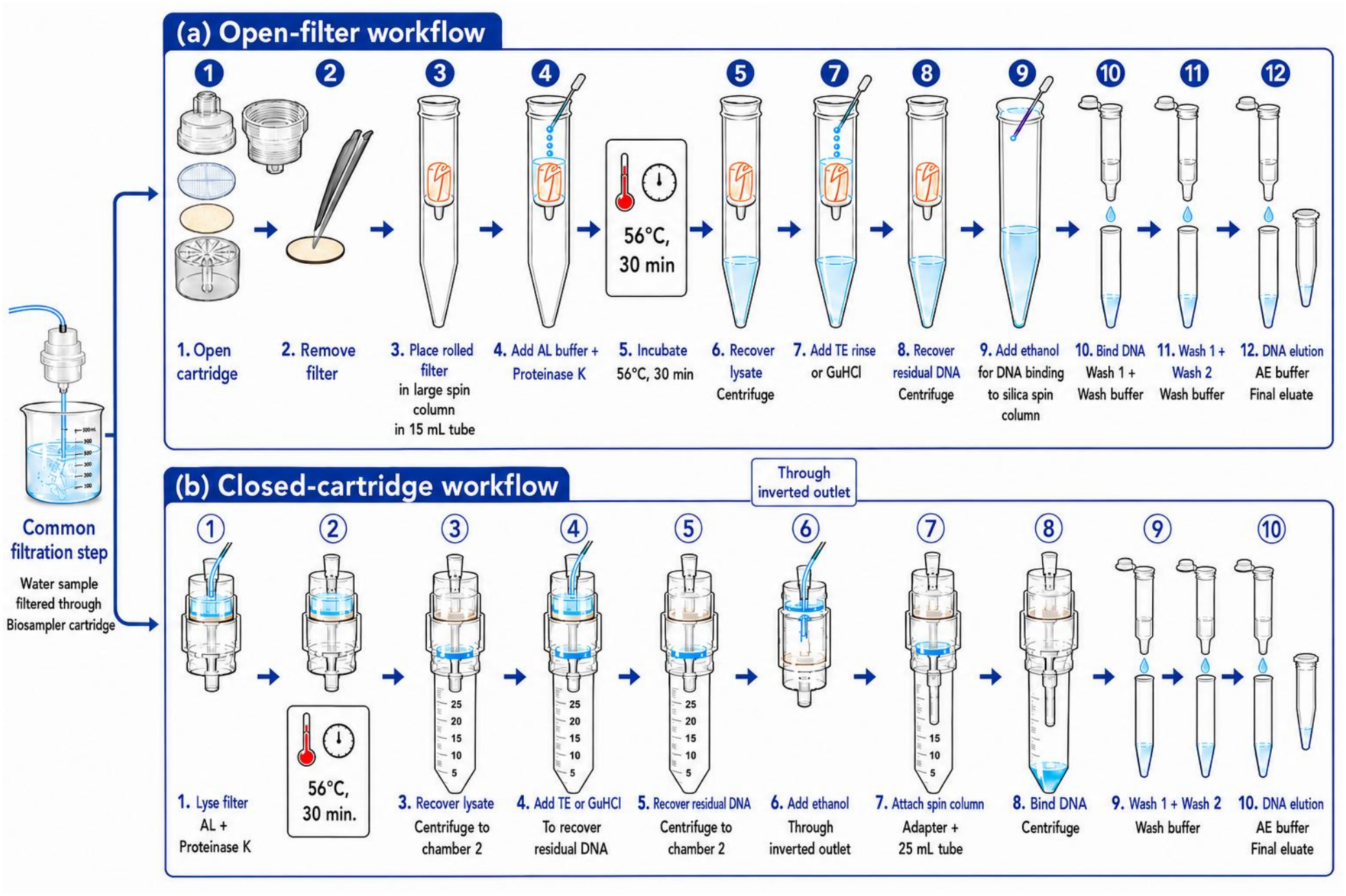
Comparative open-filter and closed-cartridge workflows for eDNA extraction after water filtration using the Biosampler cartridge. Tank or lake water was filtered through the cartridge to capture eDNA on the internal glass-fiber filter. **(a)** In the open workflow, the cartridge was opened and the filter was removed for tube-based extraction. **(b)** In the closed workflow, lysis, residual eDNA recovery, ethanol addition, spin-column binding, washing, and elution were performed using the cartridge-based configuration. The closed workflow reduced direct filter handling while retaining downstream silica-column purification

The reagent sequence and volumes used for DNA1 followed the glass-fiber filter protocol described in the *Environmental DNA Sampling and Experiment Manual, Version 3.0* (The eDNA Society, 2025), using DNeasy Blood & Tissue Kit reagents and silica membranes (QIAGEN, Hilden, Germany). In the closed-cartridge workflow, these steps were performed while the filter remained inside the Biosampler cartridge. DNA1 consisted of the initial Buffer AL–Proteinase K lysate and the subsequent TE rinse. To evaluate DNA remaining on the filter after the DNA1 extraction, the same filter was subjected to two additional recovery steps using 650 µL of 4 M guanidine hydrochloride, generating the DNA2 and DNA3 fractions. In the sequential extraction format, DNA1, DNA2, and DNA3 were purified separately. In the combined extraction format, the Buffer AL–Proteinase K lysate, TE rinse, and two guanidine hydrochloride recovery fractions were pooled before ethanol addition and purified together using a single silica column. Thus, the guanidine hydrochloride recovery steps and the combined pooling procedure were modifications introduced in this study. Calculations of summed sequential recovery and the percentage contributions of DNA1, DNA2, and DNA3 are described in Appendix S1, Section S6 (Online Resource 1).

The open-filter and closed-cartridge workflows were evaluated as complete extraction-handling configurations. The main procedural differences were filter handling and lysate loading. In the closed workflow, the filter remained inside the cartridge, and the extracts were transferred through the cartridge-to-column interface. In the open workflow, the cartridge was opened, the filter was removed for external tube-based processing, and the lysate was loaded onto the silica column using a vacuum manifold.

For the Buffer AL–Proteinase K step, filters were incubated with 400 µL Buffer AL and 40 µL Proteinase K at 56 °C for 30 min. The lysate was recovered by centrifugation, followed by a 220 µL TE rinse. For each residual-recovery step, 650 µL of 4 M guanidine hydrochloride was added to the same filter and recovered by centrifugation without incubation. Ethanol was added before spin-column loading: 400 µL for DNA1, 600 µL for each guanidine hydrochloride fraction, and 1,600 µL for the pooled combined extract.

For closed-cartridge extraction, lysates were recovered from chamber 1 into chamber 2 by centrifugation for 1 min at 3,520 × *g* using an Eppendorf 5810 R centrifuge. After ethanol addition and spin-column connection, the lysate–ethanol mixture was passed through the connected spin column using the same centrifugation condition. For open-filter extraction, the lysate–ethanol mixtures were passed through silica spin columns using a vacuum manifold with 50 mL tube extensions as loading reservoirs.

After loading, spin columns from both workflows were washed with DNeasy Blood & Tissue Kit wash buffers according to the glass-fiber filter protocol in the *Environmental DNA Sampling and Experiment Manual, Version 3.0*. Wash and elution centrifugation steps were performed using a HERMLE Z216M centrifuge. DNA was eluted twice with 75 µL Buffer AE, giving a final elution volume of 150 µL, and stored at −20 °C until analysis. Field-water extracts were treated with the Zymo OneStep PCR Inhibitor Removal Kit according to the manufacturer’s instructions and then reanalyzed by qPCR. Only post-treatment results were used in the final field-water detection summaries.

### 2.4. DNA quantification, qPCR, and copy-number calculation

Total eDNA concentration was measured using the Qubit double-stranded DNA (dsDNA) High Sensitivity Assay Kit according to the manufacturer’s instructions. In this study, total eDNA refers to the bulk dsDNA concentration in the extract, including target and non-target DNA from all biological sources present in the water sample. Concentrations were reported as ng/µL in the final 150 µL eluate. For sequential extraction, the DNA1, DNA2, and DNA3 fractions were measured separately and their concentrations were summed to estimate total sequential eDNA recovery. Combined extracts were measured after pooled purification.

Target common carp eDNA was quantified using a TaqMan quantitative polymerase chain reaction (qPCR) assay targeting the nuclear internal transcribed spacer 1 region of common carp (*Cyprinus carpio*), with the CpITS1 primer/probe set adapted from Minamoto et al. (2017). Additional qPCR assay details, including primer and probe sequences, are provided in Appendix S1, Section S3 and Table S2 (Online Resource 1).

Reactions were prepared in 20 µL volumes using TaqMan Environmental Master Mix 2.0 (Thermo Fisher Scientific, Waltham, MA, USA), with final primer and probe concentrations of 400 nM and 200 nM, respectively. qPCR reactions for the tank-water combined extracts used 3 µL DNA template per reaction, whereas tank-water sequential and field-water qPCR analyses used 2 µL DNA template per reaction.

Reactions were run on a QuantStudio 3 Real-Time PCR System using an initial hold at 95 °C for 10 min, followed by 45 cycles at 95 °C for 15 s and 60 °C for 30 s. Each analytical DNA extract was analyzed in technical triplicate. One tap-water filtration control and one no-template qPCR control were included on each qPCR plate to monitor contamination.

qPCR standard curves were generated using serial dilutions of synthetic common carp DNA standards on each qPCR plate. Standard-curve generation and amplification-efficiency calculations are described in Appendix S1, Section S4, with plate-specific standard-curve parameters provided in Appendix S1, Table S3 (Online Resource 1). Copy-number conversion is described in Appendix S1, Section S5, with plate-specific equations provided in Appendix S1, Table S4 (Online Resource 1). Technical qPCR replicates were converted individually to copies/reaction using the corresponding plate-specific standard curve. The resulting values were averaged within each filtration and extraction replicate and then converted to copies/sample using the final elution volume and qPCR template volume. The standard curves are shown in Fig. S2 (Online Resource 1). Raw technical-replicate Ct values for tank-water combined and sequential qPCR analyses are provided in Appendix S2, Tables S7a and S10a, respectively; corresponding standard-curve and negative-control Ct values are provided in Tables S7b and S10b (Online Resource 1).

For the exploratory field-water analysis, an operational detection-classification threshold was used. Reactions with cycle-threshold (Ct) values ≤40 were classified as positive, reactions with Ct values >40 were classified as late, non-quantifiable amplification, and undetermined reactions were classified as not detected. A field-water combined-extraction sample was considered positive when at least one of three technical replicates produced a Ct value ≤40. For sequential-extraction field-water samples, a sample was considered positive when at least one technical replicate from any extraction fraction produced a Ct value ≤40. The field-water detection-classification scheme is described in Appendix S1, Section S7, and field-water detection classifications are summarized in Appendix S2, Tables S12 and S13 (Online Resource 1). The corresponding raw numerical Ct values for field-water combined and sequential extraction are provided in Appendix S2, Tables S12 and S13, respectively (Online Resource 1). Field-water testing was treated as an operational feasibility assessment, and because detections occurred at late Ct values after inhibitor removal, results were interpreted as detection-status data rather than quantitative copy-number comparisons.

### 2.5. Statistical analysis

Results are reported as mean ± standard deviation. Statistical analyses were performed in R version 4.4.2. All tests were two-sided, and *P* < 0.05 was considered statistically significant. The experimental unit for closed-cartridge and open-filter comparisons was one filtration and extraction replicate generated from homogenized water. Technical qPCR replicates were not treated as independent observations.

Closed-cartridge and open-filter workflows were compared using Welch’s two-sample *t*-tests, without assuming equal variances. Total eDNA concentrations measured by Qubit were analyzed on the original ng/µL scale. Tank-water common carp eDNA copy numbers were log₁₀-transformed before statistical analysis. Raw copy-number values are reported as copies/sample for biological interpretation.

Sequential DNA1, DNA2, and DNA3 recovery was summarized descriptively. Within each workflow, the percentage contribution of each fraction was calculated by dividing the group mean recovery for that fraction by the sum of the group means for DNA1, DNA2, and DNA3. Exploratory closed-versus-open comparisons of sequential fractions are reported in Appendix S2, Table S10 (Online Resource 1).

Field-water results were summarized at both the reaction and sample levels. Reaction-level detection rates were reported descriptively because technical qPCR replicates from the same extract were not independent. Closed-cartridge and open-filter workflows were compared at the sample level using two-sided Fisher’s exact tests.

## 3. Results

### 3.1. Biosampler cartridge design and stability

The assembled Biosampler cartridge, internal configuration, and example operational connections are shown in Fig. 1. The cartridge accommodated the single 31 mm, 0.45 µm glass-fiber filter used in this study and allowed the filter to remain enclosed during reagent addition and lysate recovery (Fig. 1a–c). The cartridge could be used in several operational configurations, including positioning in a 25 mL tube for centrifugation, connection to a Luer-lock syringe, vacuum-assisted filtration, tubing-connected filtration, and cartridge-to-tube lysate handling (Fig. 1d–h). These configurations demonstrate the design versatility of the cartridge; however, the tubing-connected configuration shown in Fig. 1g was illustrative and was not used in the experiments reported here.

During the experiments, the cartridge components remained functional after bleach-based decontamination, with no visible deformation, leakage, loss of fit, or functional failure. Autoclave compatibility was evaluated separately as a one-cycle material-stability assessment. After autoclaving at 121 °C and 103 kPa for 20 min, no component type showed a significant change in mean weight, and all parts retained proper fit and assembly (Appendix S2, Table S5 in Online Resource 1). All tap-water filtration controls and no-template qPCR controls were negative, indicating no detectable contamination during sample processing or qPCR setup under the tested laboratory conditions.

### 3.2. Sequential extraction showed residual eDNA recovery after the DNA1 extraction

Sequential extraction was used to determine whether recoverable eDNA remained associated with the glass-fiber filter after the DNA1 extraction, which consisted of the initial Buffer AL–Proteinase K lysate and the subsequent TE rinse. Most common carp eDNA was recovered in DNA1 in both workflows, with additional recovery in DNA2 and, to a lesser extent, DNA3 (Fig. 3a, b). Supporting summary data are provided in Appendix S2, Tables S6 and S9, with raw Ct values in Table S10a and standard-curve and negative-control Ct values in Table S10b (Online Resource 1).

In the closed-cartridge workflow, DNA1 yielded 1.62 × 10⁶ ± 0.69 × 10⁶ copies/sample, DNA2 yielded 0.61 × 10⁶ ± 0.22 × 10⁶ copies/sample, and DNA3 yielded 0.07 × 10⁶ ± 0.04 × 10⁶ copies/sample. Based on the group mean recovery values, DNA1 accounted for 70.5% of summed common carp eDNA recovery, DNA2 for 26.5%, and DNA3 for 3.0%.

The open-filter workflow showed a similar overall distribution. DNA1 yielded 1.50 × 10⁶ ± 0.66 × 10⁶ copies/sample, DNA2 yielded 0.72 × 10⁶ ± 0.31 × 10⁶ copies/sample, and DNA3 yielded 0.28 × 10⁶ ± 0.17 × 10⁶ copies/sample. Based on the group mean recovery values, these fractions represented 60.2%, 28.7%, and 11.1% of summed common carp eDNA recovery, respectively. Qubit measurements showed a similar pattern, with DNA1 contributing the largest proportion of total eDNA recovery in both workflows (Fig. 3c, d; Appendix S2, Tables S6 and S9 in Online Resource 1).

Exploratory Welch’s two-sample *t*-tests of log₁₀-transformed copies/sample showed no significant closed-cartridge versus open-filter differences for DNA1, DNA2, DNA3, or summed sequential recovery (Appendix S2, Table S10 in Online Resource 1). Nevertheless, the sequential extraction results demonstrated that recoverable eDNA remained associated with the filter after DNA1, particularly in the first guanidine hydrochloride recovery fraction. These findings supported incorporating residual-eDNA recovery into the combined extraction workflow.

**Fig. 3.**
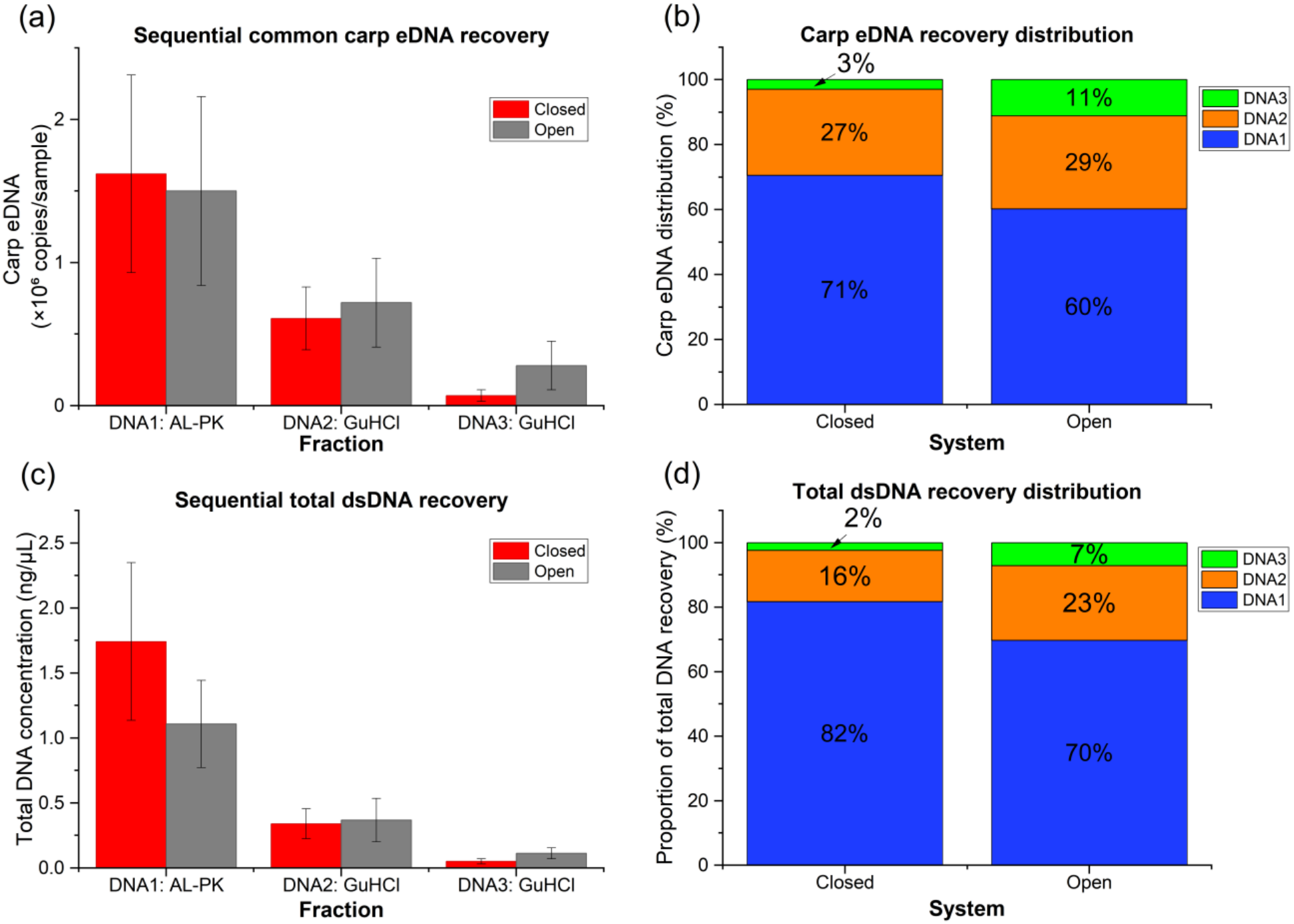
Distribution of recovered eDNA among sequential extraction fractions from tank-water filtration and extraction replicates. DNA1 consisted of the initial Buffer AL–Proteinase K lysate and TE rinse. DNA2 and DNA3 were two subsequent guanidine hydrochloride residual-recovery fractions collected from the same filter after DNA1. All fractions were purified separately. **(a)** Common carp eDNA recovery in DNA1, DNA2, and DNA3 for the closed-cartridge and open-filter workflows. **(b)** Descriptive percentage contribution of each fraction to summed common carp eDNA recovery, calculated from group mean recovery values. **(c)** Total eDNA concentration measured by Qubit for each fraction. **(d)** Descriptive percentage contribution of each fraction to summed total eDNA recovery, calculated from group mean recovery values. Values in panels (a) and (c) represent mean ± standard deviation from eight filtration and extraction replicates per workflow. Panels (b) and (d) show descriptive percentage contributions calculated from group mean recovery values

### 3.3. Combined extraction improved total eDNA recovery in the closed-cartridge workflow

Sequential purification of DNA1, DNA2, and DNA3 required additional handling, processing time, and silica columns. Therefore, the extraction was converted to a combined format in which the Buffer AL–Proteinase K lysate, TE rinse, and two guanidine hydrochloride residual-recovery fractions were pooled before ethanol addition and purified using a single silica column.

Tank-water samples were used to compare closed-cartridge and open-filter workflows using this combined extraction format. Across the qPCR datasets, amplification efficiencies ranged from 90.7% to 99.6%, with *R*^2^ values ranging from 0.982 to 0.999 (Appendix S1, Table S3 in Online Resource 1).

Closed-cartridge combined extraction recovered more total eDNA than open-filter extraction (Fig. 4a; Appendix S2, Table S6 in Online Resource 1). Mean total eDNA concentration was 3.42 ± 0.75 ng/µL for the closed-cartridge workflow and 2.68 ± 0.73 ng/µL for the open-filter workflow, corresponding to a 1.28-fold difference. The difference was statistically significant by Welch’s two-sample *t*-test, *t*_21.98_ = 2.45, *P* = 0.023.

Common carp eDNA recovery was numerically higher in the closed-cartridge workflow, but the difference was not statistically significant (Fig. 4b). Supporting summary data are provided in Appendix S2, Table S6, with raw Ct values in Table S7a and standard-curve and negative-control Ct values in Table S7b (Online Resource 1). Closed-cartridge extraction yielded 2.76 × 10⁶ ± 1.33 × 10⁶ copies/sample, compared with 2.09 × 10⁶ ± 1.08 × 10⁶ copies/sample for open-filter extraction, corresponding to a 1.32-fold numerical difference. On the log₁₀-transformed copies/sample scale, the difference was not significant by Welch’s two-sample *t*-test, *t*_22_ = 1.37, *P* = 0.183. Thus, under the tested tank-water conditions, the closed-cartridge workflow recovered significantly more total eDNA, whereas common carp eDNA recovery did not differ significantly between workflows.

**Fig. 4.**
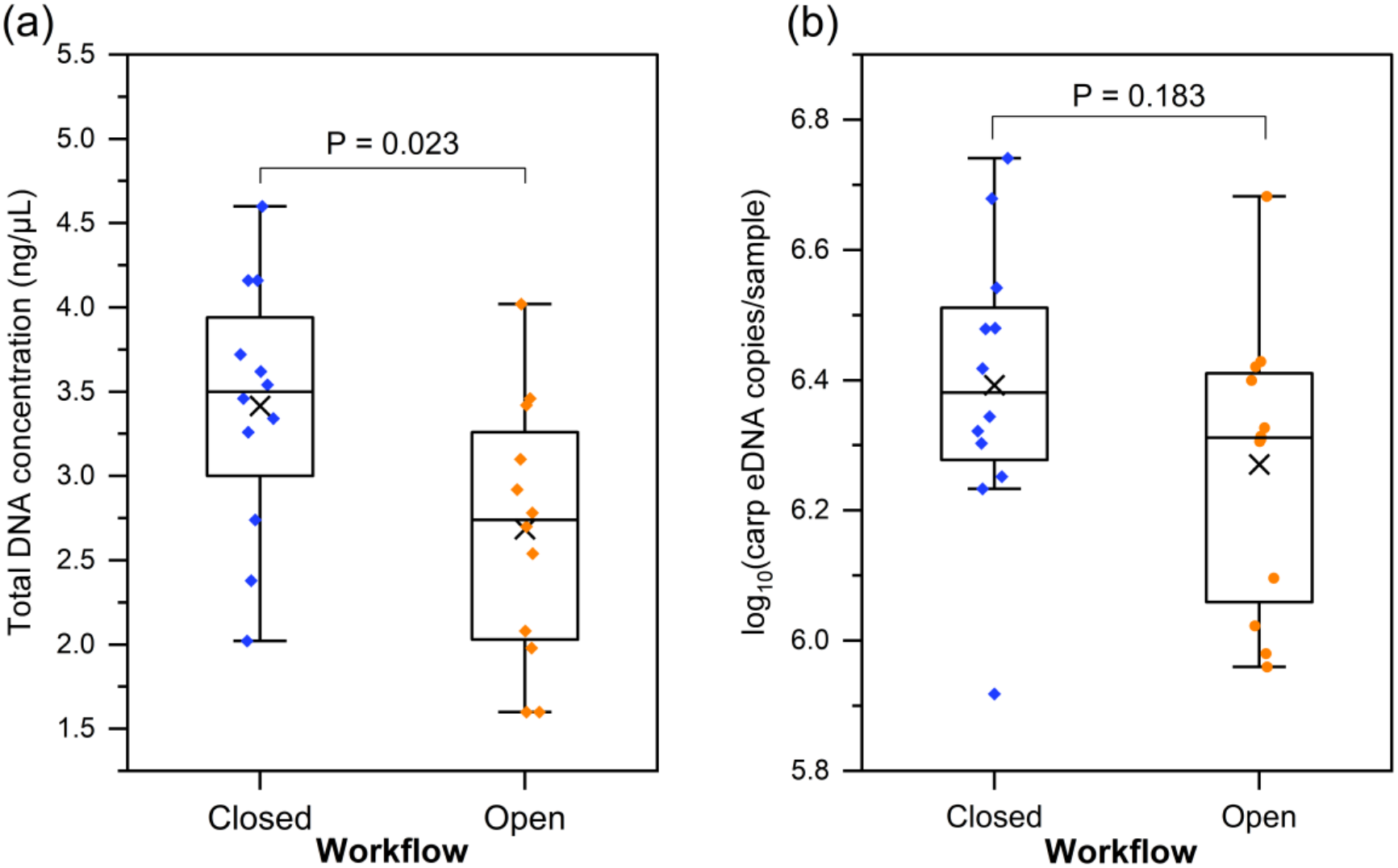
Tank-water combined extraction performance of closed-cartridge and open-filter workflows. **(a)** Total eDNA concentration measured by Qubit fluorometry. **(b)** Common carp eDNA recovery expressed as log₁₀(copies/sample). Individual points represent independent filtration and extraction replicates generated from homogenized tank water (*n* = 12 per workflow). Boxes show the median and interquartile range, whiskers show the non-outlier range, and X symbols indicate group means. Workflows were compared using two-sided Welch’s two-sample t-tests. Total eDNA concentration was analyzed on the original ng/µL scale, whereas common carp eDNA copy numbers were analyzed after log₁₀ transformation. P values are shown above the comparisons

### 3.4. Field-water common carp eDNA was detected after inhibitor removal

Field-water samples were used to assess whether the Biosampler workflows could recover amplifiable common carp eDNA from a complex environmental matrix. No common carp eDNA was detected by qPCR in the untreated field-water extracts. Following treatment with the Zymo OneStep PCR Inhibitor Removal Kit, common carp eDNA was detected in a subset of samples. This response was consistent with matrix-associated PCR inhibition in the untreated extracts, although inhibition was not quantified using an internal amplification control. Field-water results were therefore reported only after inhibitor-removal treatment and interpreted as detection-status data rather than quantitative copy-number comparisons (Fig. 5).

**Fig. 5.**
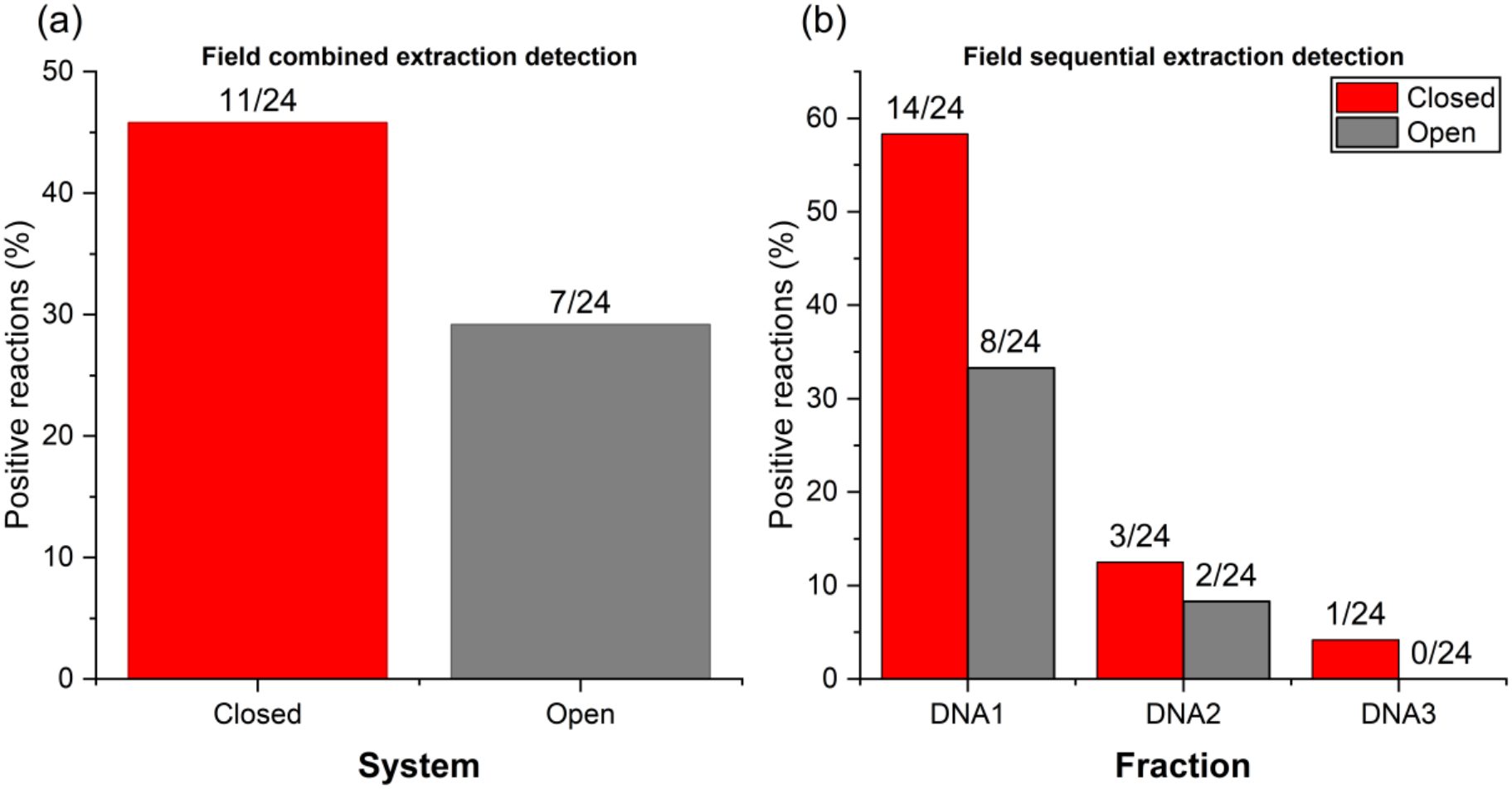
Field-water common carp eDNA detection after inhibitor removal for combined and sequential extraction workflows. **(a)** Descriptive reaction-level detection rates for combined extraction in the closed-cartridge and open-filter configurations. **(b)** Descriptive reaction-level detection rates by sequential extraction fraction. Numerical ratios above the bars indicate positive qPCR reactions out of the total number of reactions analyzed. An operational threshold of Ct ≤ 40 was used to classify positive reactions. Reactions with Ct >40 were classified as late, non-quantifiable amplification and excluded from positive detection counts. Reaction-level rates were not tested statistically because technical qPCR replicates from the same extract were not independent. Sample-level closed-cartridge and open-filter detection frequencies were compared using two-sided Fisher’s exact tests. Field-water results were interpreted as exploratory detection-status data rather than quantitative recovery comparisons

For combined extraction, the closed-cartridge workflow produced 11 positive reactions among 24 qPCR reactions, corresponding to a descriptive reaction-level detection rate of 45.8% (Fig. 5a). The open-filter workflow produced 7 positive reactions among 24 reactions, corresponding to a detection rate of 29.2%. One additional open-filter reaction produced a Ct value >40 and was classified as late, non-quantifiable amplification. At the sample level, common carp eDNA was detected in 6 of 8 closed-cartridge samples and 4 of 8 open-filter samples. The difference was not statistically significant by two-sided Fisher’s exact test, *P* = 0.608. Reaction-level detection summaries are provided in Appendix S2, Table S11, and raw Ct classifications are provided in Table S12 (Online Resource 1).

For sequential extraction, 18 of 72 closed-cartridge reactions were positive, corresponding to a descriptive reaction-level detection rate of 25.0% (Fig. 5b). In the open-filter workflow, 10 of 72 reactions were positive, corresponding to a detection rate of 13.9%. Two additional open-filter reactions produced Ct values >40 and were classified as late, non-quantifiable amplification.

Most sequential field-water detections occurred in DNA1. In the closed-cartridge workflow, 14 of 24 DNA1 reactions, 3 of 24 DNA2 reactions, and 1 of 24 DNA3 reactions were positive. In the open-filter workflow, 8 of 24 DNA1 reactions and 2 of 24 DNA2 reactions were positive, whereas no DNA3 reactions were positive after applying the Ct ≤ 40 operational threshold. These fraction-level reaction counts were summarized descriptively. At the sample level, common carp eDNA was detected in 6 of 8 closed-cartridge samples and 5 of 8 open-filter samples, with no significant difference by two-sided Fisher’s exact test, *P* = 1.000. Raw Ct classifications are provided in Appendix S2, Table S13 (Online Resource 1).

After inhibitor removal, both Biosampler workflows recovered amplifiable common carp eDNA from field-water samples. Because amplification was intermittent and generally occurred at late Ct values, the field-water results were interpreted as an exploratory demonstration of workflow feasibility rather than as a quantitative comparison of eDNA recovery between the two configurations.

## 4. Discussion

### 4.1. Controlled comparison of open-filter and closed-cartridge workflows

This study evaluated whether a reusable Biosampler cartridge could support eDNA filtration and extraction while allowing a controlled comparison between open-filter and closed-cartridge workflows. Because both configurations used the same 0.45 µm glass-fiber filter format, extraction chemistry, silica-membrane purification chemistry, elution volume, and qPCR assay, the comparison focused primarily on the effect of extraction configuration rather than differences in capture material or downstream analysis.

This controlled comparison is important because eDNA recovery can vary with capture method, filter material, pore size, storage conditions, and extraction protocol (Deiner et al., 2015; Eichmiller et al., 2016; Hinlo et al., 2017; Rodriguez et al., 2025). Previous comparisons between open GF/F filtration and enclosed Sterivex filtration have shown method-dependent differences in eDNA quantification (Takahashi et al., 2020), while broader evaluations of filtration formats, filter types, pore sizes, and enclosed systems have also shown that eDNA capture and detection can vary across workflows (Li et al., 2018; Spens et al., 2017). Recovery from enclosed cartridge systems can also vary with extraction protocol (Wong et al., 2020). By testing open-filter and closed-cartridge extraction within the same Biosampler cartridge, the study held several common sources of variation constant and allowed the comparison to focus on the extraction-handling configuration: retaining the filter inside the cartridge versus removing it for open extraction.

### 4.2. Sequential extraction showed residual eDNA after the manual-based DNA1 recovery step

Sequential extraction was used to test whether residual eDNA remained associated with the glass-fiber filter after DNA1 recovery, which included AL–Proteinase K lysis followed by a TE rinse. In this design, the initial DNA1 recovery was not replaced or modified; rather, additional guanidine hydrochloride recovery steps were performed afterward to determine whether recoverable eDNA remained associated with the same filter. GuHCl was therefore evaluated as a residual-eDNA recovery step, not as an alternative to the AL-Proteinase K lysis chemistry.

This approach is relevant because glass-fiber filters can retain biological material, extracellular DNA, and particle-associated DNA within the filter matrix. As a chaotropic salt, GuHCl may promote additional DNA release by weakening interactions among DNA, proteins, suspended particles, and the filter matrix. The goal was therefore to determine whether an optional residual-eDNA recovery step could improve total recovery when maximum eDNA yield is important, consistent with previous work showing that extraction chemistry and upstream processing can strongly influence eDNA recovery (Eichmiller et al., 2016; Hinlo et al., 2017).

The sequential extraction results showed that most recoverable eDNA was obtained in DNA1, the initial AL–Proteinase K lysate plus TE rinse, but additional eDNA remained associated with the filter and could be recovered by subsequent GuHCl steps (Fig. 3). In the closed-cartridge workflow, DNA1, DNA2, and DNA3 represented 70.5%, 26.5%, and 3.0% of summed sequential common carp eDNA recovery, respectively. In the open-filter workflow, the corresponding fractions were 60.2%, 28.7%, and 11.1%. The first GuHCl step recovered a substantial residual fraction, whereas the second GuHCl step produced diminishing recovery, particularly in the closed-cartridge workflow. These results showed that the GuHCl steps contributed additional eDNA to the cumulative recovery from the same filter. These findings supported incorporating the GuHCl residual-recovery steps into the combined extraction workflow.

However, purifying DNA1, DNA2, and DNA3 separately is less practical for routine monitoring because it increases handling, purification steps, and analysis time. The sequential experiment showed that, after DNA1 was recovered using the glass-fiber filter protocol described in the *Environmental DNA Sampling and Experiment Manual, Version 3.0*, the additional GuHCl steps recovered residual eDNA remaining on the same filter. Although the additional GuHCl steps recovered residual eDNA, the recovery chemistry was not systematically optimized in this study. Further evaluation of GuHCl concentration, reagent volume, contact time, and downstream binding conditions is needed to maximize recovery while maintaining a practical workflow. Therefore, the combined extraction format pooled the AL–Proteinase K lysate, TE rinse, and GuHCl residual-recovery fractions before a single silica-column purification. This format retained the benefit of residual-eDNA recovery while keeping the workflow more practical for applied eDNA processing.

### 4.3. Combined extraction incorporated residual-eDNA recovery and increased total eDNA recovery

The combined workflow was evaluated as a practical implementation of the residual-eDNA recovery concept. Instead of purifying sequential fractions separately, eDNA recovered during the AL–Proteinase K lysis, TE rinse, and GuHCl recovery steps was pooled before one purification. In the closed-cartridge configuration, this workflow also avoided direct filter removal and transfer because the filter remained inside the cartridge during lysis and residual-eDNA recovery. After ethanol addition, the lysate–ethanol mixture could be passed directly from the cartridge into a connected spin column by centrifugation, reducing manual loading while preserving standard silica-column purification.

When considered descriptively across the separate experiments, the combined extracts showed higher common carp eDNA and total eDNA recovery than the DNA1 fractions alone in both workflows, consistent with the contribution of the added GuHCl residual-recovery steps. Because the sequential and combined experiments were conducted separately, this observation was not treated as a direct statistical comparison.

Under controlled tank-water conditions, closed-cartridge combined extraction recovered significantly more total eDNA than open-filter extraction, 3.42 ± 0.75 ng/µL versus 2.68 ± 0.73 ng/µL; Welch’s two-sample *t*-test, *t*₂₁.₉₈ = 2.45, *P* = 0.023. Target common carp eDNA recovery was also higher on average in the closed-cartridge workflow, 2.76 × 10⁶ ± 1.33 × 10⁶ copies/sample versus 2.09 × 10⁶ ± 1.08 × 10⁶ copies/sample, corresponding to a 1.32-fold numerical increase, but this difference was not statistically significant; Welch’s two-sample *t*-test, *t*₂₂ = 1.37, *P* = 0.183 (Fig. 4).

Because the comparison involved complete extraction-handling configurations, the higher total eDNA recovery observed in the closed-cartridge workflow should be interpreted as a workflow-level effect potentially associated with differences in filter handling, extract transfer, and cartridge-to-column loading. Both workflows used the same filter type, extraction chemistry, silica-membrane purification chemistry, and elution volume.

This distinction is important because the Qubit assay provides a bulk measurement of double-stranded DNA, reported here as total eDNA, whereas qPCR measures only the common carp ITS-1 target.

Differences between total DNA yield and target-specific qPCR performance have also been reported in eDNA workflow comparisons (Andruszkiewicz Allan et al., 2025; Rodriguez et al., 2025). Therefore, higher total eDNA recovery should not be interpreted as evidence of significantly higher target common carp eDNA recovery. The higher total eDNA recovery in the closed-cartridge workflow may reflect more consistent reagent contact, reduced transfer loss, and fewer manual filter-handling steps. In the open-filter workflow, filter removal introduces forceps transfer, filter folding, external tube contact, and possible loss or retention of small liquid volumes. These steps may increase variability, especially when DNA concentrations are low, and reduced filter handling has been proposed as an advantage of enclosed or semi-enclosed eDNA workflows (Spens et al., 2017; Thomas et al., 2019). The present results therefore support the closed-cartridge combined workflow as an extraction option that increased total eDNA recovery under the tested tank-water conditions, while target common carp eDNA recovery did not differ significantly between workflows. However, these results should not be interpreted to mean that closed-cartridge extraction will always outperform open-filter workflows across all matrices, targets, or protocols.

### 4.4. Field-water testing demonstrated feasibility after inhibitor removal

Before inhibitor removal, no common carp eDNA was detected by qPCR in the field-water extracts. Detection after Zymo OneStep treatment was consistent with PCR inhibition in the untreated extracts, although inhibition was not quantified using an internal positive control, spike-in recovery assay, or dilution series. Field-water results were therefore interpreted after inhibitor removal (Fig. 5).

In the combined field-water extraction, the closed-cartridge workflow produced 11 positive reactions among 24 qPCR reactions, compared with 7 among 24 reactions in the open-filter workflow. At the sample level, common carp eDNA was detected in 6 of 8 closed-cartridge samples and 4 of 8 open-filter samples, but this difference was not statistically significant by Fisher’s exact test, *P* = 0.608. Sequential field-water detections were also infrequent, with 18 of 72 positive reactions in the closed-cartridge workflow and 10 of 72 in the open-filter workflow. At the sample level, common carp eDNA was detected in 6 of 8 closed-cartridge samples and 5 of 8 open-filter samples, with no significant difference between workflows by Fisher’s exact test, *P* = 1.000.

Because detections were infrequent, generally occurred at late Ct values, and were based on eight filtration and extraction replicates per workflow, the field-water results should be interpreted as exploratory feasibility data rather than as a quantitative comparison of extraction performance. These results showed that both Biosampler workflows recovered amplifiable common carp eDNA from field water under the tested conditions after inhibitor removal, while also supporting the need to consider inhibition, low template concentration, and sampling variability in field eDNA studies (Goldberg et al., 2016; Lance & Guan, 2020; McKee et al., 2015).

### 4.5. Reusability, limitations, and future directions

The reusable and openable design is a practical advantage of the Biosampler. During the experiments, the cartridge components remained functional after bleach-based decontamination, with no visible deformation, leakage, loss of fit, or functional failure. All tap-water filtration controls and no-template qPCR controls were negative, indicating no detectable contamination during sample processing or qPCR setup under the tested laboratory conditions, consistent with broader efforts to develop reusable, field-compatible, and standardized eDNA filtration systems (DeHart et al., 2023; Yamahara et al., 2025).

Several limitations remain. This study evaluated the cartridge using one target species, one qPCR assay, one glass-fiber filter type, and one extraction chemistry/protocol framework. Although this design helped isolate the effect of open-filter versus closed-cartridge extraction, additional protocols should be tested to determine how broadly the cartridge can support different eDNA workflows. In addition, the filtration and extraction replicates originated from homogenized water pools, and the field assessment was limited to one site and sampling event; therefore, broader variation among independent tanks, sampling locations, and environmental conditions was not evaluated.

Future work should also test stacked-filter configurations because the Biosampler was designed to accommodate multiple filters. This would determine whether stacked filters can increase filtration capacity and reduce clogging in particle-rich samples, especially because filter properties can affect both eDNA enrichment and filtration performance (Liu et al., 2024). Finally, the closed-cartridge Biosampler workflow should be compared directly with established enclosed systems such as Sterivex using matched samples and comparable analytical conditions.

## 5. Conclusions

This study demonstrated that the reusable, openable Biosampler cartridge can support both open-filter and closed-cartridge eDNA extraction using the same glass-fiber filter, extraction chemistry, silica-membrane purification procedure, and final elution volume. Sequential extraction showed that recoverable eDNA remained on the filter after DNA1 recovery using the glass-fiber filter protocol described in the *Environmental DNA Sampling and Experiment Manual, Version 3.0*. The additional GuHCl steps recovered residual eDNA, supporting their incorporation into a combined extraction format in which all recovery fractions were pooled before a single silica-column purification. Under controlled tank-water conditions, closed-cartridge combined extraction recovered significantly more total eDNA than open-filter extraction, with mean concentrations of 3.42 ± 0.75 and 2.68 ± 0.73 ng/µL, respectively. However, common carp eDNA recovery did not differ significantly between workflows. After inhibitor removal, both workflows recovered amplifiable common carp eDNA from field-water samples, supporting their feasibility for environmental matrices. The principal added value of the Biosampler is its ability to provide matched open-filter and closed-cartridge processing within the same reusable device while reducing direct filter handling and enabling additional residual-eDNA recovery from the same filter.

Further evaluation across independent water sources, filter types, target organisms, environmental matrices, and optimized recovery conditions is needed to establish the broader applicability of the workflow.

## Supporting information

Supplementary Information (Online Resource 1)

## Acknowledgments

The authors gratefully acknowledge the Minnesota Aquatic Invasive Species Research Center at the University of Minnesota for providing common carp tank-water samples containing eDNA and thank Leland Feist for facilitating sample access, provision, and coordination.

## Statements and Declarations

### Author contributions

Akli Zarouri conceived the study, designed the Biosampler cartridge workflow, performed the filtration and extraction experiments, analyzed the data, prepared the figures, and wrote the original manuscript draft. Anil Kumar Meher contributed to the experimental work, data analysis, and manuscript revision. Abdennour Abbas supervised and managed the project, secured funding, and reviewed and revised the manuscript. All authors read and approved the final manuscript.

### Data availability

The data supporting the findings of this study, including raw qPCR cycle-threshold (Ct) values, summary DNA recovery data, figures, and statistical results, are provided in the Supplementary Information (Online Resource 1).

### Ethics approval

Not applicable. This study analyzed environmental water samples and did not involve human participants or vertebrate animal experimentation.

### Consent to participate

Not applicable.

### Consent for publication

Not applicable.

### Ethical responsibilities of authors

All authors have read, understood, and have complied as applicable with the statement on “Ethical responsibilities of Authors” as found in the Instructions for Authors.

## Supplementary Information

**Online Resource 1.** Supplementary extraction protocols, cartridge assembly and operational configurations, autoclave-stability data, qPCR assay information, standard-curve and copy-number calculations, raw cycle-threshold data, field-water detection classifications, and supporting statistical summaries.

## References

Andruszkiewicz Allan, E., Shaffer, M. R., Kelly, R. P., & Parsons, K. (2025). Optimizing target-to-total DNA ratio in eDNA studies: Effects of sampling, preservation, and extraction methods on single-species detection. PeerJ, 13, e20127. 10.7717/peerj.20127

Carim, K. J., McKelvey, K. S., Young, M. K., Wilcox, T. M., & Schwartz, M. K. (2016). A protocol for collecting environmental DNA samples from streams (General Technical Report RMRS-GTR-355). U.S. Department of Agriculture, Forest Service, Rocky Mountain Research Station. 10.2737/RMRS-GTR-355

Cruaud, P., Vigneron, A., Fradette, M.-S., Charette, S. J., Rodriguez, M. J., Dorea, C. C., & Culley, A. I. (2017). Open the Sterivex™ casing: An easy and effective way to improve DNA extraction yields. Limnology and Oceanography: Methods, 15(12), 1015–1020. 10.1002/lom3.10221

DeHart, H. M., Gasser, M. T., Dixon, J., & Thielen, P. (2023). An aquatic environmental DNA filtration system to maximize recovery potential and promote filtration approach standardization. PeerJ, 11, e15360. 10.7717/peerj.15360

Deiner, K., Lopez, J., Bourne, S., Holman, L. E., Seymour, M., Grey, E. K., Lacoursière-Roussel, A., Li, Y., Renshaw, M. A., Pfrender, M. E., Rius, M., Bernatchez, L., & Lodge, D. M. (2018). Optimising the detection of marine taxonomic richness using environmental DNA metabarcoding: The effects of filter material, pore size and extraction method. Metabarcoding and Metagenomics, 2, e28963. 10.3897/mbmg.2.28963

Deiner, K., Walser, J.-C., Mächler, E., & Altermatt, F. (2015). Choice of capture and extraction methods affect detection of freshwater biodiversity from environmental DNA. Biological Conservation, 183, 53–63. 10.1016/j.biocon.2014.11.018

Djurhuus, A., Port, J., Closek, C. J., Yamahara, K. M., Romero-Maraccini, O., Walz, K. R., Goldsmith, D. B., Michisaki, R., Breitbart, M., Boehm, A. B., & Chavez, F. P. (2017). Evaluation of filtration and DNA extraction methods for environmental DNA biodiversity assessments across multiple trophic levels. Frontiers in Marine Science, 4, 314. 10.3389/fmars.2017.00314

The eDNA Society. (2025). Environmental DNA sampling and experiment manual (Version 3.0). https://ednasociety.org/wp-content/uploads/2025/06/eDNAmanual-eng_ver3_0_0.pdf

Eichmiller, J. J., Miller, L. M., & Sorensen, P. W. (2016). Optimizing techniques to capture and extract environmental DNA for detection and quantification of fish. Molecular Ecology Resources, 16(1), 56–68. 10.1111/1755-0998.12421

Formel, N., Enochs, I. C., Sinigalliano, C., Anderson, S. R., & Thompson, L. R. (2021). Subsurface automated samplers for eDNA (SASe) for biological monitoring and research. HardwareX, 10, e00239. 10.1016/j.ohx.2021.e00239

Goldberg, C. S., Turner, C. R., Deiner, K., Klymus, K. E., Thomsen, P. F., Murphy, M. A., Spear, S. F., McKee, A., Oyler-McCance, S. J., Cornman, R. S., Laramie, M. B., Mahon, A. R., Lance, R. F., Pilliod, D. S., Strickler, K. M., Waits, L. P., Fremier, A. K., Takahara, T., Herder, J. E., & Taberlet, P. (2016). Critical considerations for the application of environmental DNA methods to detect aquatic species. Methods in Ecology and Evolution, 7(11), 1299–1307. 10.1111/2041-210X.12595

Hinlo, R., Gleeson, D., Lintermans, M., & Furlan, E. (2017). Methods to maximise recovery of environmental DNA from water samples. PLOS ONE, 12(6), e0179251. 10.1371/journal.pone.0179251

Kumar, G., Farrell, E., Reaume, A. M., Eble, J. A., & Gaither, M. R. (2022). One size does not fit all: Tuning eDNA protocols for high- and low-turbidity water sampling. Environmental DNA, 4(1), 167–180. 10.1002/edn3.235

Lance, R. F., & Guan, X. (2020). Variation in inhibitor effects on qPCR assays and implications for eDNA surveys. Canadian Journal of Fisheries and Aquatic Sciences, 77(1), 23–33. 10.1139/cjfas-2018-0263

Laramie, M. B., Pilliod, D. S., Goldberg, C. S., & Strickler, K. M. (2015). *Environmental DNA sampling protocol—Filtering water to capture DNA from aquatic organisms* (Techniques and Methods 2-A13). U.S. Geological Survey. 10.3133/tm2A13

Li, J., Lawson Handley, L. J., Read, D. S., & Hänfling, B. (2018). The effect of filtration method on the efficiency of environmental DNA capture and quantification via metabarcoding. Molecular Ecology Resources, 18(5), 1102–1114. 10.1111/1755-0998.12899

Liu, Q., Tan, J., Wang, M., Xin, N., Qi, R., & Wang, H. (2024). Optimization of pore size and filter material for better enrichment of environmental DNA. Frontiers in Environmental Science, 12, 1422269. 10.3389/fenvs.2024.1422269

McKee, A. M., Spear, S. F., & Pierson, T. W. (2015). The effect of dilution and the use of a post-extraction nucleic acid purification column on the accuracy, precision, and inhibition of environmental DNA samples. Biological Conservation, 183, 70–76. 10.1016/j.biocon.2014.11.031

Minamoto, T., Miya, M., Sado, T., Seino, S., Doi, H., Kondoh, M., Nakamura, K., Takahara, T., Yamamoto, S., Yamanaka, H., Araki, H., Iwasaki, W., Kasai, A., Masuda, R., & Uchii, K. (2021). An illustrated manual for environmental DNA research: Water sampling guidelines and experimental protocols. Environmental DNA, 3(1), 8–13. 10.1002/edn3.121

Minamoto, T., Uchii, K., Takahara, T., Kitayoshi, T., Tsuji, S., Yamanaka, H., & Doi, H. (2017). Nuclear internal transcribed spacer-1 as a sensitive genetic marker for environmental DNA studies in common carp *Cyprinus carpio*. Molecular Ecology Resources, 17(2), 324–333. 10.1111/1755-0998.12586

Rodriguez, L. K., De Bonis, L., McKee, J., McKenna, J. A., Urvois, T., Barbaccia, E., Dillane, E., Lanfredi, C., Hjellnes, H., Jung, A., Villa, E., Azzellino, A., Westgaard, J.-I., Quéméré, E., & Thalinger, B. (2025). Inter-laboratory ring test for environmental DNA extraction protocols: Implications for marine megafauna detection using three novel qPCR assays. Metabarcoding and Metagenomics, 9, e128235. 10.3897/mbmg.9.128235

Sepulveda, A. J., Hutchins, P. R., Forstchen, M., Mckeefry, M. N., & Swigris, A. M. (2020). The elephant in the lab (and field): Contamination in aquatic environmental DNA studies. Frontiers in Ecology and Evolution, 8, 609973. 10.3389/fevo.2020.609973

Spens, J., Evans, A. R., Halfmaerten, D., Knudsen, S. W., Sengupta, M. E., Mak, S. S. T., Sigsgaard, E. E., & Hellström, M. (2017). Comparison of capture and storage methods for aqueous macrobial eDNA using an optimized extraction protocol: Advantage of enclosed filter. Methods in Ecology and Evolution, 8(5), 635– 645. 10.1111/2041-210X.12683

Taberlet, P., Coissac, E., Hajibabaei, M., & Rieseberg, L. H. (2012). Environmental DNA. Molecular Ecology, 21(8), 1789–1793. 10.1111/j.1365-294X.2012.05542.x

Takahashi, S., Sakata, M. K., Minamoto, T., & Masuda, R. (2020). Comparing the efficiency of open and enclosed filtration systems in environmental DNA quantification for fish and jellyfish. PLOS ONE, 15(4), e0231718. 10.1371/journal.pone.0231718

Thomas, A. C., Nguyen, P. L., Howard, J., & Goldberg, C. S. (2019). A self-preserving, partially biodegradable eDNA filter. Methods in Ecology and Evolution, 10(8), 1136–1141. 10.1111/2041-210X.13212

Thomsen, P. F., & Willerslev, E. (2015). Environmental DNA—An emerging tool in conservation for monitoring past and present biodiversity. Biological Conservation, 183, 4–18. 10.1016/j.biocon.2014.11.019

Wong, M. K. S., Nakao, M., & Hyodo, S. (2020). Field application of an improved protocol for environmental DNA extraction, purification, and measurement using Sterivex filter. Scientific Reports, 10, 21531. 10.1038/s41598-020-77304-7

Yamahara, K. M., Allan, E. A., Robidart, J., Wilson, W. H., Birch, J. M., Craw, P., Edson, E., Engstrom, I. B., Fukuba, T., Govindarajan, A. F., Martins, A. M., Parsons, K. M., Sieben, V. J., Thomas, A., Wilson, I., & Scholin, C. A. (2025). A state-of-the-art review of aquatic eDNA sampling technologies and instrumentation: Advancements, challenges, and future prospects. Environmental DNA, 7(4), e70170. 10.1002/edn3.70170

