## Supplementary Information (Online Resource 1) for "Reusable Biosampler Cartridge for Open-Filter and Closed-Cartridge Environmental DNA Extraction"

***Corresponding author**
Abdennour Abbas
Department of Bioproducts and Biosystems Engineering, University of Minnesota Twin Cities, 2004 Folwell Avenue, Saint Paul, MN 55108, USA
Email: aabbas@umn.edu
ORCID: 0000-0003-1957-8948

### Appendix S1. Supplementary methods

#### Supporting methods overview

This appendix provides extended methodological details supporting the main manuscript, including qPCR assay information, standard-curve calculations, copy-number conversion, sequential-recovery calculations, and field-water detection classification. Result-supporting tables, raw data tables, and extended statistical summaries are provided below in Appendix S2.

### Cartridge assembly

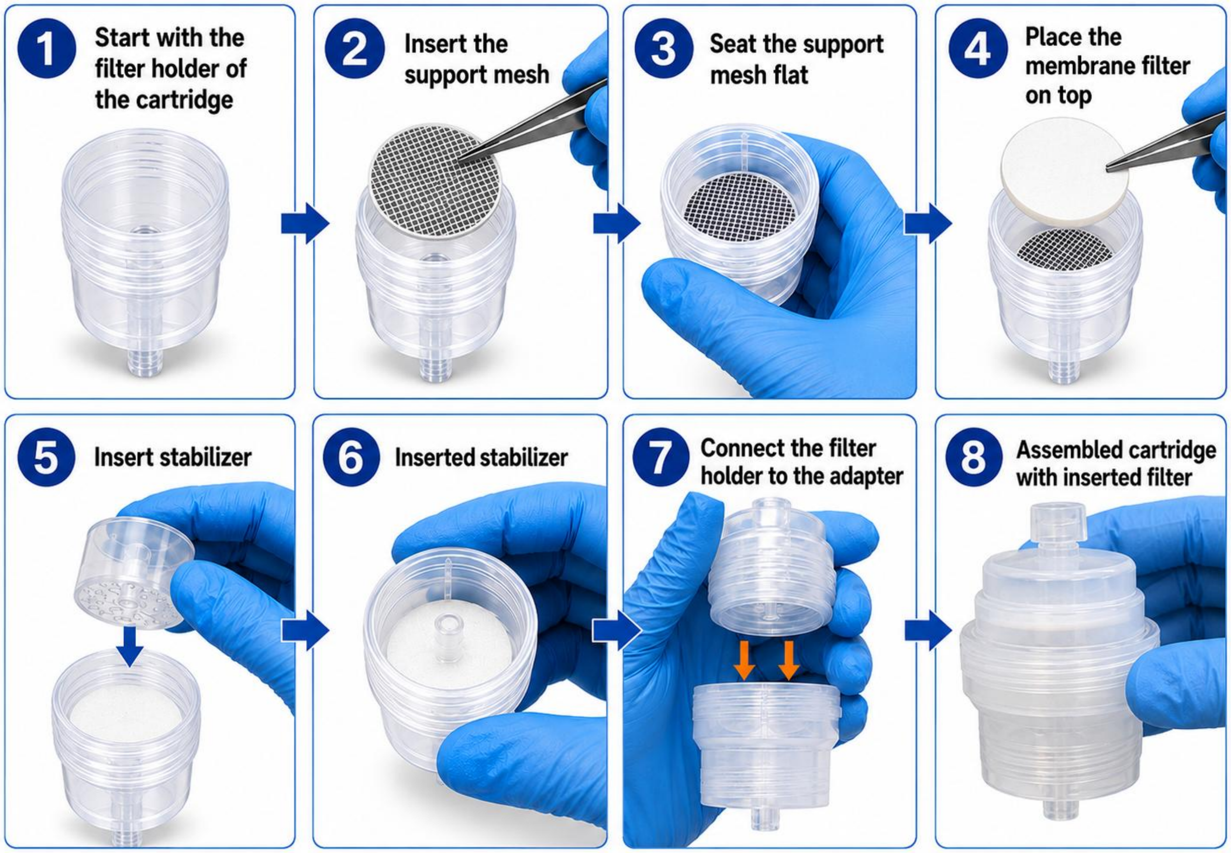

**Fig. S1** Filter installation and Biosampler cartridge assembly. (1) Empty filter holder of the Biosampler cartridge. (2) Placement of the support mesh into the filter holder. (3) Support mesh seated flat inside the filter holder. (4) Placement of the 31 mm glass-fiber filter above the support mesh. (5) Insertion of the stabilizer into the filter holder. (6) Stabilizer fully inserted, securing the filter between the support mesh and stabilizer. (7) Connection of the assembled filter holder to the cartridge adapter. (8) Fully assembled Biosampler cartridge containing the installed filter

#### ***S1a. Closed-cartridge Biosampler extraction protocol corresponding to Fig. 2***

This section provides the detailed handling procedure for the closed-cartridge Biosampler extraction workflow shown in Fig. 2. In this workflow, the filter remains inside the cartridge throughout lysis and residual DNA recovery. Reagents are added to the upper filter chamber, recovered lysates are collected in the lower cartridge chamber by centrifugation, and the lysate–ethanol mixture is passed directly from the cartridge into a connected silica spin column.

Step 1. Filter water through the Biosampler cartridge.
Water was filtered through the assembled Biosampler cartridge containing a 31 mm, 0.45 µm glass-fiber filter. After filtration, the filter remained inside the cartridge for closed-cartridge extraction.

Step 2. Keep the filter inside the cartridge.
For the closed workflow, the cartridge was not opened after filtration. The filter remained seated in the upper filter chamber, and all extraction reagents were added directly to this chamber.

Step 3. Add Buffer AL and Proteinase K to the upper chamber.
A total of 400 µL Buffer AL and 40 µL Proteinase K were added directly to the upper filter chamber containing the glass-fiber filter.

Step 4. Incubate the cartridge.
The cartridge was closed and incubated at 56°C for 30 min to allow lysis while the filter remained inside the cartridge.

Step 5. Recover the lysate into the lower chamber.
After incubation, the cartridge was centrifuged for 1 min at 3,520 × g using an Eppendorf 5810 R centrifuge. This step recovered the Buffer AL–Proteinase K lysate from the upper filter chamber into the lower chamber.

Step 6. Rinse the filter with Tris-EDTA buffer.
A 220 µL Tris-EDTA rinse was added to the same upper filter chamber and recovered into the lower chamber using the same centrifugation condition, 1 min at 3,520 × g. The Buffer AL–Proteinase K lysate and Tris-EDTA rinse together constituted the DNA1 fraction.

Step 7. Recover residual DNA with guanidine hydrochloride.
A total of 650 µL of 4 M guanidine hydrochloride was added directly to the same upper filter chamber and recovered by centrifugation for 1 min at 3,520 × g. No incubation was used for the guanidine hydrochloride recovery step. In the sequential extraction configuration, this first guanidine hydrochloride fraction was designated DNA2. A second 650 µL guanidine hydrochloride recovery step was then performed on the same filter under the same conditions to generate DNA3.

Step 8. Add ethanol.
For the sequential extraction configuration, DNA1, DNA2, and DNA3 were processed separately. Before silica-column loading, 400 µL ethanol was added to DNA1, and 600 µL ethanol was added to each guanidine hydrochloride fraction. For the combined extraction configuration, the Buffer AL–Proteinase K lysate, Tris-EDTA rinse, and two guanidine hydrochloride residual-recovery fractions were pooled before ethanol addition, and 1,600 µL ethanol was added to the pooled extract.

Step 9. Bind DNA to the connected spin column.
After ethanol addition, the silica spin column was connected to the cartridge outlet through the Luer-lock interface. The lysate–ethanol mixture was passed directly from the cartridge into the connected spin column by centrifugation for 1 min at 3,520 × g. For sequential extraction, DNA1, DNA2, and DNA3 were loaded and purified separately. For combined extraction, the pooled extract was loaded and purified once.

Step 10. Wash and elute DNA.
After sample loading, the spin column was washed according to the DNeasy Blood & Tissue Kit workflow and the Environmental DNA Sampling and Experiment Manual, Version 3.0. Wash and elution steps were performed using a HERMLE Z216M centrifuge. DNA was eluted twice with 75 µL Buffer AE, for a final elution volume of 150 µL, and stored at −20°C until analysis.

### S1b. Open-filter extraction protocol corresponding to Fig. 2

This section provides the handling procedure for the open-filter extraction workflow shown in Fig. 2. In this workflow, water was first filtered through the Biosampler cartridge, after which the cartridge was opened and the glass-fiber filter was removed for tube-based extraction.

After filtration, the cartridge was opened, and the 31 mm, 0.45 µm glass-fiber filter was removed using clean forceps. The filter was folded or rolled and placed into a medium spin-column insert positioned inside a 15 mL conical collection tube. A total of 400 µL Buffer AL and 40 µL Proteinase K were added directly to the filter, and the tube assembly was incubated at 56°C for 30 min. The Buffer AL–Proteinase K lysate was recovered by centrifugation. The filter was then rinsed with 220 µL Tris-EDTA buffer, and the rinse was recovered under the same centrifugation condition. The Buffer AL–Proteinase K lysate and Tris-EDTA rinse together constituted the DNA1 fraction.

Residual DNA was recovered from the same filter by adding 650 µL of 4 M guanidine hydrochloride and collecting the recovered fraction by centrifugation. In the sequential extraction configuration, this first guanidine hydrochloride fraction was designated DNA2. A second 650 µL guanidine hydrochloride recovery step was then performed on the same filter to generate DNA3. For sequential extraction, DNA1, DNA2, and DNA3 were purified separately. Before silica-column loading, 400 µL ethanol was added to DNA1, and 600 µL ethanol was added to each guanidine hydrochloride fraction. For combined extraction, the Buffer AL–Proteinase K lysate, Tris-EDTA rinse, and two guanidine hydrochloride residual-recovery fractions were pooled before ethanol addition, and 1,600 µL ethanol was added to the pooled extract.

After ethanol addition, extracts were loaded onto DNeasy silica columns and processed according to the DNeasy Blood & Tissue Kit workflow and the Environmental DNA Sampling and Experiment Manual, Version 3.0. DNA was eluted twice with 75 µL Buffer AE, for a final elution volume of 150 µL, and stored at −20°C until analysis.

#### S1c. Contamination controls

Six tap-water filtration controls were processed using the same Biosampler cartridges, glass-fiber filters, filtration procedures, extraction reagents, and purification workflow as the analytical samples, except that tap water was filtered instead of tank or lake water. These controls were used to assess contamination introduced during cartridge handling, filtration, extraction, and purification. No-template qPCR controls were prepared by replacing the DNA template with nuclease-free water and were used to assess contamination introduced during qPCR setup. All tap-water filtration controls and no-template qPCR controls were negative.

### S2. Autoclave stability assessment

Autoclave compatibility was evaluated as a one-cycle material-stability test separate from the routine bleach-based decontamination workflow. Six components were randomly selected from each manufactured Biosampler part type: adapter, filter holder, filter support, filter stabilizer, and cap. Each component was weighed before and after one autoclave cycle at 121°C and 15 psi for 20 min.

Weights were measured using an analytical balance with a precision of 0.001 g. For each component, the weight change was calculated as:

Weight change = weight after autoclaving − weight before autoclaving

Weight stability was evaluated using paired two-tailed t-tests comparing pre-autoclave and post-autoclave weights within each part type. $P < 0.05$ was considered statistically significant. Individual before/after autoclave weight measurements are provided in Table S1, and summarized weight-stability statistics are provided in Appendix S2, Table S5.

### S3. qPCR assay information

Target common carp eDNA was quantified using a TaqMan qPCR assay targeting the nuclear internal transcribed spacer 1 region of common carp (*Cyprinus carpio*), with the CpITS1 primer/probe set adapted from Minamoto et al. (2017). Primer and probe sequences and final reaction concentrations are provided in Table S2.

Each qPCR reaction was prepared in a 20 µL final volume using TaqMan Environmental Master Mix 2.0, forward and reverse primers, probe, DNA template, and nuclease-free water. Tank-water combined extraction reactions used

3 µL DNA template per reaction. Tank-water sequential extraction and field-water reactions used 2 µL DNA template per reaction. Each DNA extract was analyzed in technical triplicate.

### S4. qPCR standard curves and amplification efficiency

qPCR standard curves were generated using serial dilutions of synthetic common carp DNA standards included on each qPCR plate. For each plate, the standard curve was generated from the mean Ct value of each standard dilution. Plate-specific slope and intercept values were used for copy-number calculations.

Amplification efficiency was calculated from the standard-curve slope as:

$$E\ (\%) = (10^{(-1/\text{slope})} - 1) \times 100$$

where E is the amplification efficiency. Standard-curve performance, including slope, intercept, amplification efficiency, and $R^2$ values, is summarized in Table S3. Plate-specific qPCR equations used for copy-number calculation are provided in Table S4, and qPCR standard curves are shown in Fig. S2.

### S5. qPCR copy-number calculation

Copy number per qPCR reaction was calculated from the plate-specific standard curve:

$$\text{copies/reaction} = 10^{((\text{Ct} - \text{intercept}) / \text{slope})}$$

where Ct is the measured cycle threshold, and slope and intercept were obtained from the corresponding qPCR plate. Because qPCR standard-curve slopes are negative, this equation is equivalent to:

$$\text{copies/reaction} = 10^{((\text{intercept} - \text{Ct}) / |\text{slope}|)}$$

Technical qPCR replicates were first converted individually to copies/reaction using the appropriate plate-specific standard-curve equation. The resulting copies/reaction values were then averaged for each biological sample before conversion to copies/sample.

All DNA extracts were eluted in 150 µL Buffer AE. For tank-water combined extraction samples, qPCR reactions used 3 µL DNA template; therefore, copies/sample were calculated as:

$$\text{copies/sample} = \text{copies/reaction} \times 50$$

For tank-water sequential extraction samples, qPCR reactions used 2 µL DNA template; therefore, copies/sample were calculated as:

$$\text{copies/sample} = \text{copies/reaction} \times 75$$

Field-water qPCR reactions also used 2 µL template, but field-water results were interpreted using detection status rather than quantitative copy-number summaries because detections were low-level and occurred after inhibitor removal.

Raw Ct values were retained at the technical-replicate level and linked to the corresponding qPCR plate because copy-number conversion used plate-specific standard-curve equations. Tank-water combined and sequential raw Ct values are provided in Appendix S2, Tables S7a and S10a, respectively, with corresponding standard-curve and negative-control Ct values in Tables S7b and S10b.

### S6. Sequential-recovery calculations

For sequential extraction, DNA1, DNA2, and DNA3 were calculated separately. Summed sequential recovery was calculated as:

total sequential recovery = DNA1 + DNA2 + DNA3

For percentage contribution of each sequential fraction, the mean recovery of each fraction was divided by the summed mean recovery across DNA1, DNA2, and DNA3 within the same extraction configuration:

fraction contribution (%) = (mean fraction recovery / summed mean recovery) × 100

### S7. Field-water qPCR detection classification

Field-water qPCR results were summarized using detection-status classification because amplification was low-frequency and near the lower detection range of the assay. Reactions were classified as follows:

Ct ≤40: positive detection
Ct >40: late, non-quantifiable amplification
Undetermined: not detected

A field-water sample was classified as positive when at least one of its three technical qPCR replicates produced Ct ≤40. Late Ct >40 reactions were retained in the raw Ct tables but were excluded from positive detection counts and copy-number summaries. For sequential extraction, a sample was classified as positive when at least one technical replicate from any fraction produced Ct ≤40.

### S8. Method-supporting tables and figure

**Table S1.** Raw autoclave weight measurements for Biosampler cartridge components.

| Component | Replicate | Weight before autoclaving, g | Weight after autoclaving, g | Change, g |
| --- | --- | --- | --- | --- |
| Adapter | 1 | 11.269 | 11.268 | −0.001 |
| Adapter | 2 | 11.307 | 11.307 | 0 |
| Adapter | 3 | 11.279 | 11.278 | −0.001 |
| Adapter | 4 | 11.275 | 11.276 | 0.001 |
| Adapter | 5 | 11.337 | 11.338 | 0.001 |
| Adapter | 6 | 11.284 | 11.284 | 0 |
| Filter holder | 1 | 8.404 | 8.400 | −0.004 |
| Filter holder | 2 | 8.365 | 8.365 | 0 |
| Filter holder | 3 | 8.374 | 8.373 | −0.001 |
| Filter holder | 4 | 8.379 | 8.378 | −0.001 |
| Filter holder | 5 | 8.477 | 8.477 | 0 |
| Filter holder | 6 | 8.394 | 8.395 | 0.001 |
| Filter support | 1 | 0.712 | 0.712 | 0 |
| Filter support | 2 | 0.707 | 0.709 | 0.002 |
| Filter support | 3 | 0.708 | 0.709 | 0.001 |
| Filter support | 4 | 0.711 | 0.711 | 0 |
| Filter support | 5 | 0.708 | 0.707 | −0.001 |
| Filter support | 6 | 0.707 | 0.706 | −0.001 |
| Filter stabilizer | 1 | 0.474 | 0.476 | 0.002 |

| | | | | |
|---|---|---|---|---|
| Filter stabilizer | 2 | 0.472 | 0.473 | 0.001 |
| Filter stabilizer | 3 | 0.473 | 0.473 | 0 |
| Filter stabilizer | 4 | 0.473 | 0.474 | 0.001 |
| Filter stabilizer | 5 | 0.475 | 0.475 | 0 |
| Filter stabilizer | 6 | 0.473 | 0.472 | −0.001 |
| Cap | 1 | 0.455 | 0.455 | 0 |
| Cap | 2 | 0.456 | 0.456 | 0 |
| Cap | 3 | 0.455 | 0.456 | 0.001 |
| Cap | 4 | 0.456 | 0.457 | 0.001 |
| Cap | 5 | 0.455 | 0.456 | 0.001 |
| Cap | 6 | 0.46 | 0.460 | 0 |

***Note:*** *Components were weighed before and after autoclaving at 121°C and 15 psi for 20 min. Change was calculated as weight after autoclaving minus weight before autoclaving.*

**Table S2.** Primer and probe sequences used for common carp eDNA qPCR.

| Assay component | Sequence (5′–3′) | Length (nt) | Final concentration (nM) |
|---|---|---|---|
| Forward primer | TTCAAAGACCCCCCGTAAC | 19 | 400 |
| Reverse primer | GCCATGCCGCACACA | 15 | 400 |
| TaqMan probe | TCACGACCCCCCTTATTTTTTCCAAAACC | 29 | 200 |
| Gblock | GCCGGGACCGTGGGTTCAAAGACCCCCCGTAAC<br>AGGGGGCGCCCGTCCGGGGTCACGACCCCCCTT<br>ATTTTTTCCAAAACCCCTGTGTGCGGCATGGCCT<br>CGAAAACCTCAAACAAAAAGAGTACAACTCTTA<br>GCGGTGGATCACTCGGCTCGTGCGTCAATA | 163 | - |

***Note:*** *Primers and probe targeted the common carp nuclear ITS-1 region and were adapted from Minamoto et al. (2017). Final concentrations refer to concentrations in the 20 µL qPCR reaction.*

**Table S3.** qPCR standard-curve performance for common carp eDNA copy-number calculations.

| Dataset | Slope | Intercept | Efficiency (%) | $R^2$ |
|---|---|---|---|---|
| **Tank combined** | −3.3325 | 39.716 | **99.60** | 0.993 |
| **Tank sequential plate 1** | −3.4240 | 39.836 | **95.90** | 0.986 |
| **Tank sequential plate 2** | −3.4428 | 39.904 | **95.20** | 0.988 |
| **Field combined** | −3.5681 | 40.657 | **90.70** | 0.998 |
| **Field sequential plate 1** | −3.5349 | 42.563 | **91.80** | 0.982 |
| **Field sequential plate 2** | −3.3339 | 38.140 | **99.50** | 0.999 |

**Table S4.** Plate-specific qPCR equations used for common carp eDNA copy-number calculation.

| Dataset | Slope | Intercept | Efficiency (%) | $R^2$ | Template volume (μL) | Conversion factor |
|---|---|---|---|---|---|---|
| Field combined | −3.5681 | 40.657 | 90.7 | 0.998 | 2 | Detection-status analysis only |
| Field sequential plate 1 | −3.5349 | 42.563 | 91.8 | 0.982 | 2 | Detection-status analysis only |
| Field sequential plate 2 | −3.3339 | 38.140 | 99.5 | 0.999 | 2 | Detection-status analysis only |
| Tank combined | −3.3325 | 39.716 | 99.6 | 0.993 | 3 | ×50 |
| Tank sequential plate 1 | −3.4240 | 39.836 | 95.9 | 0.986 | 2 | ×75 |
| Tank sequential plate 2 | −3.4428 | 39.904 | 95.2 | 0.988 | 2 | ×75 |

***Note:*** *Standard curves followed the form Ct = slope × $\log_{10}$(copies/reaction) + intercept. Copies/reaction were calculated as 10^((Ct − intercept)/slope), equivalent to 10^((intercept − Ct)/|slope|) because slopes were negative. For tank-water copy-number summaries, copies/sample were calculated as copies/reaction × 50 for combined extraction because 3 μL template was used per reaction and the final elution volume was 150 μL, and as copies/reaction × 75 for sequential extraction because 2 μL template was used per reaction and the final elution volume was 150 μL. Field-water qPCR results were used for detection-status analysis rather than quantitative recovery comparison.*

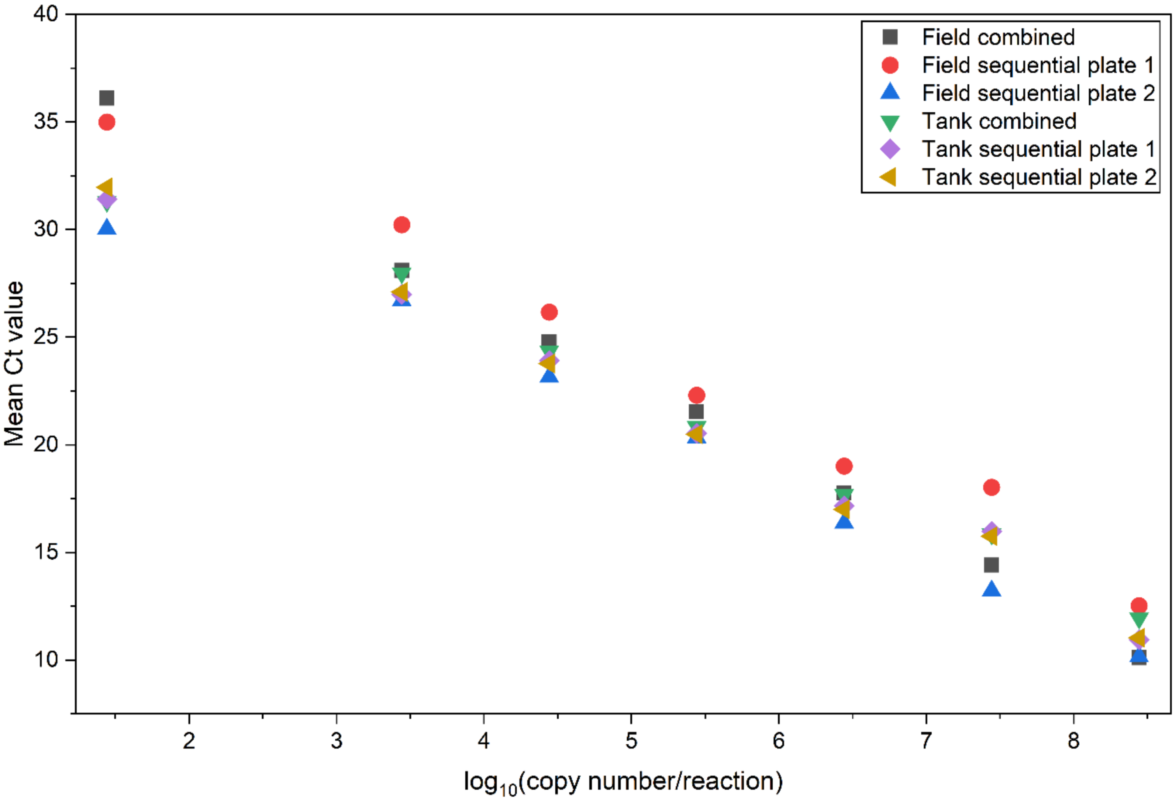

**Fig. S2** qPCR standard curves used for common carp eDNA copy-number calculation. Standard curves were generated from serial dilutions of synthetic common carp DNA and included on each qPCR plate. Points represent mean Ct values for each standard dilution plotted against $\log_{10}$ copies/reaction. Plate-specific standard curves were used to calculate copies/reaction before conversion to copies/sample using the corresponding qPCR template volume and final elution volume. Standard-curve slope, intercept, amplification efficiency, and $R^2$ values are provided in Table S3, and plate-specific copy-number equations are provided in Table S4

### Appendix S2. Supplementary results and supporting data

This appendix provides result-supporting data tables, raw field-water Ct classifications, and extended statistical summaries for the Biosampler cartridge experiments.

***Table S5.*** *Weight stability of Biosampler cartridge components after autoclave sterilization.*

| Component | n | Weight before autoclaving, g | Weight after autoclaving, g | Mean change, g | P value |
|---|---|---|---|---|---|
| Adapter | 6 | 11.292 ± 0.026 | 11.292 ± 0.026 | 0 | 1.000 |
| Filter holder | 6 | 8.399 ± 0.041 | 8.398 ± 0.041 | −0.001 | 0.289 |
| Filter support | 6 | 0.709 ± 0.002 | 0.709 ± 0.002 | 0 | 0.741 |
| Filter stabilizer | 6 | 0.473 ± 0.001 | 0.474 ± 0.001 | 0.001 | 0.296 |
| Cap | 6 | 0.456 ± 0.002 | 0.457 ± 0.002 | 0.001 | 0.076 |

***Note:*** *Values are mean ± standard deviation. P values were calculated using paired two-tailed t-tests comparing pre-autoclave and post-autoclave weights within each component type. No component showed a significant weight change after autoclaving.*

**Table S6.** Summary of tank-water DNA recovery for combined and sequential extraction workflows.

| Dataset | System | Fraction/workflow | n | qPCR copies/reaction, mean ± SD | Common carp eDNA copies/sample, mean ± SD | Total eDNA, ng/µL, mean ± SD |
| --- | --- | --- | --- | --- | --- | --- |
| Tank combined | Closed | Combined AL-PK + GuHCl | 12 | 55,111 ± 26,564 | 2,755,550 ± 1,328,200 | 3.42 ± 0.75 |
| Tank combined | Open | Combined AL-PK + GuHCl | 12 | 41,767 ± 21,506 | 2,088,350 ± 1,075,300 | 2.68 ± 0.73 |
| Tank sequential | Closed | DNA1: AL-PK | 8 | 21,538 ± 9,165 | 1,615,350 ± 687,375 | 1.742 ± 0.606 |
| Tank sequential | Closed | DNA2: GuHCl | 8 | 8,109 ± 2,973 | 608,175 ± 222,975 | 0.340 ± 0.115 |
| Tank sequential | Closed | DNA3: GuHCl | 8 | 920 ± 582 | 69,000 ± 43,650 | 0.051 ± 0.020 |
| Tank sequential | Open | DNA1: AL-PK | 8 | 20,060 ± 8,864 | 1,504,500 ± 664,800 | 1.107 ± 0.336 |
| Tank sequential | Open | DNA2: GuHCl | 8 | 9,572 ± 4,122 | 717,900 ± 309,150 | 0.368 ± 0.166 |
| Tank sequential | Open | DNA3: GuHCl | 8 | 3,701 ± 2,266 | 277,575 ± 169,950 | 0.113 ± 0.043 |

**Table S7.** Statistical comparison of tank-water common carp ITS-1 eDNA recovery between closed and open Biosampler configurations.

| Parameter | Value |
| --- | --- |
| Dataset | Tank combined extraction |
| Measurement | Common carp ITS-1 eDNA copies/sample |
| n, closed | 12 |
| n, open | 12 |
| Closed raw mean ± SD | $2.76 \times 10^6 \pm 1.33 \times 10^6$ copies/sample |
| Open raw mean ± SD | $2.09 \times 10^6 \pm 1.08 \times 10^6$ copies/sample |
| Fold difference, closed/open | 1.32 |
| Closed log10 mean ± SD | 6.393 ± 0.219 |
| Open log10 mean ± SD | 6.271 ± 0.216 |

| | |
|---|---|
| Scale used for statistical test | log10(copies/sample) |
| Test | Welch’s two-sample t-test |
| t | 1.37 |
| df | 22 |
| P value | 0.183 |

***Note:*** *Raw copy-number values are shown as mean ± standard deviation to preserve biological interpretability. Statistical comparison of qPCR-derived copy-number data was performed using log10(copies/sample), because qPCR copy-number data are multiplicative and commonly right-skewed. Technical qPCR replicates were first converted to copies/reaction using the plate-specific standard curve, averaged by biological sample, converted to copies/sample, and then log10-transformed before statistical testing. The fold difference was calculated from the raw mean copies/sample values. Welch’s two-sample t-test was used to compare closed and open configurations on the log10-transformed scale, and the test statistic, effective degrees of freedom, and P value are reported as t, df, and P, respectively. For the tank combined extraction comparison,* $t = 1.37$*,* $df = 22.00$*, and* $P = 0.183$*; therefore, the higher mean recovery observed in the closed configuration was interpreted as a numerical increase rather than a statistically significant difference. Field-water qPCR results were not included in this table because they were interpreted using detection-status analysis rather than quantitative copy-number comparison.*

Tables S7a and S7b provide the raw technical-replicate Ct values, standard-curve Ct values, and negative-control Ct values supporting the tank-water combined extraction qPCR dataset.

**Table S7a. Raw technical-replicate Ct values for tank-water combined extraction.**

| Workflow | Sample | Ct Replicate 1 | Ct Replicate 2 | Ct Replicate 3 | Mean Ct | SD Ct | Detection status |
|---|---|---|---|---|---|---|---|
| Closed | Cl 1 | 24.822 | 24.512 | 24.507 | 24.614 | 0.18 | Positive |
| Closed | Cl 2 | 24.303 | 24.112 | 24.299 | 24.238 | 0.109 | Positive |
| Closed | Cl 3 | 23.912 | 23.6 | 23.87 | 23.794 | 0.169 | Positive |
| Closed | Cl 4 | 22.086 | 23.546 | 23.69 | 23.107 | 0.887 | Positive |
| Closed | Cl 5 | 24.666 | 23.914 | 24.457 | 24.346 | 0.388 | Positive |
| Closed | Cl 6 | 23.426 | 23.647 | 23.674 | 23.582 | 0.136 | Positive |
| Closed | Cl 7 | 22.514 | 23.436 | 23.68 | 23.21 | 0.615 | Positive |
| Closed | Cl 8 | 24.41 | 24.086 | 24.683 | 24.393 | 0.299 | Positive |
| Closed | Cl 9 | 23.492 | 24.214 | 23.735 | 23.814 | 0.367 | Positive |
| Closed | Cl 10 | 24.516 | 24.54 | 24.57 | 24.542 | 0.027 | Positive |
| Closed | Cl 11 | 24.107 | 24.119 | 23.769 | 23.998 | 0.199 | Positive |
| Closed | Cl 12 | 26.367 | 25.753 | 25.117 | 25.746 | 0.625 | Positive |
| Open | Op 1 | 24.274 | 24.273 | 24.33 | 24.292 | 0.033 | Positive |
| Open | Op 2 | 23.607 | 22.292 | 24.02 | 23.306 | 0.902 | Positive |
| Open | Op 3 | 23.845 | 24.142 | 24.182 | 24.056 | 0.184 | Positive |
| Open | Op 4 | 24.122 | 24.264 | 24.79 | 24.392 | 0.352 | Positive |
| Open | Op 5 | 23.796 | 23.934 | 24.147 | 23.959 | 0.177 | Positive |
| Open | Op 6 | 24.191 | 24.492 | 24.343 | 24.342 | 0.151 | Positive |
| Open | Op 7 | 25.502 | 25.424 | 25.421 | 25.449 | 0.046 | Positive |

| | | | | | | | |
|---|---|---:|---:|---:|---:|---:|---|
| Open | Op 8 | 25.28 | 25.06 | 25.638 | 25.326 | 0.292 | Positive |
| Open | Op 9 | 23.996 | 23.847 | 24.106 | 23.983 | 0.13 | Positive |
| Open | Op 10 | 24.358 | 24.413 | 24.295 | 24.355 | 0.059 | Positive |
| Open | Op 11 | 25.481 | 25.434 | 25.643 | 25.519 | 0.11 | Positive |
| Open | Op 12 | 25.685 | 24.7 | 24.976 | 25.12 | 0.508 | Positive |

***Note:*** *Ct values are shown for three technical qPCR replicates per biological filtration sample. The tank-water combined extraction qPCR used 3 µL DNA template per reaction. Mean Ct and SD Ct were calculated from the three technical replicates for each biological sample. Detection status was assigned at the sample level; all tank-water combined extraction samples amplified within the positive Ct range.*

**Table S7b. Standard-curve and negative-control Ct values for tank-water combined extraction qPCR.**

| Plate ID | Reaction | Ct Replicate 1 | Ct Replicate 2 | Mean Ct | SD Ct | Status |
|---|---|---:|---:|---:|---:|---|
| Combined plate | S1 | 11.543 | 12.351 | 11.947 | 0.57 | Standard |
| Combined plate | S2 | 15.831 | 15.875 | 15.853 | 0.03 | Standard |
| Combined plate | S3 | 17.383 | 17.989 | 17.686 | 0.43 | Standard |
| Combined plate | S4 | 20.71 | 20.984 | 20.847 | 0.19 | Standard |
| Combined plate | S5 | 24.21 | 24.491 | 24.351 | 0.2 | Standard |
| Combined plate | S6 | 27.664 | 28.302 | 27.983 | 0.45 | Standard |
| Combined plate | S7 | 31.342 | 31.287 | 31.314 | 0.04 | Standard |
| Combined plate | S8 | 35.155 | 36.805 | 35.98 | 1.17 | Standard |
| Combined plate | S9 | 36.309 | Undetermined | 36.309 | — | Standard |
| Combined plate | TFC1 | Undetermined | Undetermined | — | — | Tap-water filtration control |
| Combined plate | NTC | Undetermined | Undetermined | — | — | Negative control |

***Note:*** *S1–S9 represent the common carp qPCR standard-curve dilution series for the tank-water combined extraction qPCR plate. Standards were run in duplicate.* TFC1 *represents the tap-water filtration control, and NTC represents the DNA-free, nuclease-free water no-template control. Undetermined control reactions were classified as negative. For S9, one standard replicate amplified and one replicate was undetermined; therefore, the detected Ct value was retained as the reported Ct for that standard level.*

**Table S8. Comparison of combined extraction and summed sequential extraction in tank-water samples.**

| System | Workflow | qPCR copies/reaction, mean | Common carp eDNA copies/sample, mean | Total eDNA, ng/µL, mean ± SD |
| --- | --- | --- | --- | --- |
| Closed | Combined AL-PK + GuHCl | 55,111 | 2,755,550 | 3.42 ± 0.75 |
| Closed | Sequential total, DNA1 + DNA2 + DNA3 | 30,567 | 2,292,525 | 2.13 ± 0.66 |
| Open | Combined AL-PK + GuHCl | 41,767 | 2,088,350 | 2.68 ± 0.73 |
| Open | Sequential total, DNA1 + DNA2 + DNA3 | 33,333 | 2,499,975 | 1.59 ± 0.51 |

***Note:*** *Combined extraction represents pooled AL-Proteinase K and guanidine hydrochloride lysates purified in a single spin-column step. Sequential total represents DNA1 + DNA2 + DNA3. Common carp eDNA copies/sample were calculated as copies/reaction × 50 for combined extraction because 3 µL template was used, and copies/reaction × 75 for sequential extraction because 2 µL template was used. Fold comparisons are descriptive because combined and sequential workflows were performed as separate experiments.*

**Table S9.** Percentage contribution of sequential extraction fractions to total recovery in tank-water samples.

| Measurement | System | DNA1: AL-PK (%) | DNA2: GuHCl (%) | DNA3: GuHCl (%) | Total (%) |
| --- | --- | --- | --- | --- | --- |
| Common carp eDNA copies | Closed | 70.5 | 26.5 | 3.0 | 100.0 |
| Common carp eDNA copies | Open | 60.2 | 28.7 | 11.1 | 100.0 |
| Total eDNA | Closed | 81.7 | 15.9 | 2.4 | 100.0 |
| Total eDNA | Open | 69.7 | 23.2 | 7.1 | 100.0 |

***Note:*** *Percentages were calculated from mean recovery values for each sequential extraction fraction within each system. eDNA1 represents the initial AL-Proteinase K extraction fraction, while eDNA2 and eDNA3 represent subsequent guanidine hydrochloride recovery fractions. Common carp eDNA percentages were calculated from total copies/sample; total eDNA percentages were calculated from Qubit dsDNA concentrations.*

**Table S10.** Exploratory comparison of tank-water sequential common carp ITS-1 eDNA recovery between closed and open Biosampler configurations.

| Fraction | n closed | n open | Closed raw mean ± SD | Open raw mean ± SD | Closed log10 mean ± SD | Open log10 mean ± SD | t | df | P value |
| --- | --- | --- | --- | --- | --- | --- | --- | --- | --- |

| | | | | | | | | | |
|---|---|---|---|---|---|---|---|---|---|
| DNA1: AL-PK | 8 | 8 | 1.62 ± 0.69 | 1.50 ± 0.66 | 6.166 ± 0.215 | 6.073 ± 0.431 | 0.550 | 10.260 | 0.597 |
| DNA2: GuHCl | 8 | 8 | 0.61 ± 0.22 | 0.72 ± 0.31 | 5.751 ± 0.193 | 5.745 ± 0.455 | 0.040 | 9.440 | 0.971 |
| DNA3: GuHCl | 8 | 8 | 0.07 ± 0.04 | 0.28 ± 0.17 | 4.752 ± 0.310 | 5.213 ± 0.646 | −1.82 | 10.050 | 0.099 |
| DNA1 + DNA2 + DNA3 | 8 | 8 | 2.29 ± 0.81 | 2.50 ± 1.03 | 6.333 ± 0.171 | 6.296 ± 0.434 | 0.230 | 9.120 | 0.826 |

***Note:*** *Raw mean values are reported as* $\times 10^6$ *copies/sample. Ct values were converted to copies/reaction using plate-specific standard curves before conversion to copies/sample. Plate 1 used slope = −3.4240 and intercept = 39.836; Plate 2 used slope = −3.4428 and intercept = 39.904. Statistical comparisons were performed using Welch’s two-sample t-tests on log10(copies/sample). These fraction-level comparisons were exploratory because DNA1, DNA2, and DNA3 were repeated extraction fractions from the same original filter.*

Tables S10a and S10b provide the raw technical-replicate Ct values, standard-curve Ct values, and negative-control Ct values supporting the tank-water sequential extraction qPCR dataset. Plate identity is reported because sequential samples were analyzed across two qPCR plates.

**Table S10a.** Raw technical-replicate Ct values for tank-water sequential extraction.

| Plate ID | Workflow | Sample | Fraction | Ct Replicate 1 | Ct Replicate 2 | Ct Replicate 3 | Mean Ct | SD Ct | Detection status |
|---|---|---|---|---|---|---|---|---|---|
| Sequential plate 1 | Closed | Cl1 | DNA1 | 25.769 | 25.926 | 25.777 | 25.824 | 0.09 | Positive |
| Sequential plate 1 | Closed | Cl2 | DNA1 | 24.902 | 24.924 | 24.883 | 24.903 | 0.02 | Positive |
| Sequential plate 1 | Closed | Cl3 | DNA1 | 24.66 | 24.599 | 24.557 | 24.606 | 0.05 | Positive |
| Sequential plate 1 | Closed | Cl4 | DNA1 | 24.75 | 24.822 | 24.625 | 24.732 | 0.1 | Positive |
| Sequential plate 1 | Closed | Cl1 | DNA2 | 26.833 | 26.978 | 26.858 | 26.89 | 0.08 | Positive |
| Sequential plate 1 | Closed | Cl2 | DNA2 | 26.555 | 26.696 | 26.806 | 26.686 | 0.13 | Positive |
| Sequential plate 1 | Closed | Cl3 | DNA2 | 26.83 | 26.707 | 26.836 | 26.791 | 0.07 | Positive |
| Sequential plate 1 | Closed | Cl4 | DNA2 | 26.29 | 26.278 | 26.189 | 26.252 | 0.06 | Positive |
| Sequential plate 1 | Closed | Cl1 | DNA3 | 29.138 | 28.901 | 28.897 | 28.979 | 0.14 | Positive |

| | | | | | | | | | |
|---|---|---|---|---|---|---|---|---|---|
| Sequential plate 1 | Closed | Cl2 | DNA3 | 29.975 | 30.177 | 30.018 | 30.057 | 0.11 | Positive |
| Sequential plate 1 | Closed | Cl3 | DNA3 | 31.294 | 31.335 | 31.378 | 31.336 | 0.04 | Positive |
| Sequential plate 1 | Closed | Cl4 | DNA3 | 31.945 | 31.305 | 31.673 | 31.641 | 0.32 | Positive |
| Sequential plate 1 | Open | Op1 | DNA1 | 24.756 | 24.615 | 24.513 | 24.628 | 0.12 | Positive |
| Sequential plate 1 | Open | Op2 | DNA1 | 24.925 | 25.116 | 24.83 | 24.957 | 0.15 | Positive |
| Sequential plate 1 | Open | Op3 | DNA1 | 25.188 | 25.417 | 25.123 | 25.243 | 0.15 | Positive |
| Sequential plate 1 | Open | Op4 | DNA1 | 25.215 | 25.362 | 25.302 | 25.293 | 0.07 | Positive |
| Sequential plate 1 | Open | Op1 | DNA2 | 25.494 | 25.716 | 26.009 | 25.74 | 0.26 | Positive |
| Sequential plate 1 | Open | Op2 | DNA2 | 26.377 | 26.362 | 26.314 | 26.351 | 0.03 | Positive |
| Sequential plate 1 | Open | Op3 | DNA2 | 25.82 | 26.097 | 26.031 | 25.983 | 0.15 | Positive |
| Sequential plate 1 | Open | Op4 | DNA2 | 26.484 | 26.632 | 26.591 | 26.569 | 0.08 | Positive |
| Sequential plate 1 | Open | Op1 | DNA3 | 27.542 | 27.418 | 27.498 | 27.486 | 0.06 | Positive |
| Sequential plate 1 | Open | Op2 | DNA3 | 27.321 | 27.405 | 27.374 | 27.367 | 0.04 | Positive |
| Sequential plate 1 | Open | Op3 | DNA3 | 27.283 | 27.124 | 27.186 | 27.198 | 0.08 | Positive |
| Sequential plate 1 | Open | Op4 | DNA3 | 27.265 | 27.373 | 27.354 | 27.331 | 0.06 | Positive |
| Sequential plate 2 | Closed | Cl5 | DNA1 | 26.162 | 26.082 | 26.158 | 26.134 | 0.05 | Positive |
| Sequential plate 2 | Closed | Cl6 | DNA1 | 24.623 | 24.269 | 24.385 | 24.426 | 0.18 | Positive |
| Sequential plate 2 | Closed | Cl7 | DNA1 | 26.119 | 26.125 | 25.911 | 26.052 | 0.12 | Positive |
| Sequential plate 2 | Closed | Cl8 | DNA1 | 24.385 | 24.474 | 24.467 | 24.442 | 0.05 | Positive |
| Sequential plate 2 | Closed | Cl5 | DNA2 | 26.223 | 25.875 | 26.143 | 26.08 | 0.18 | Positive |
| Sequential plate 2 | Closed | Cl6 | DNA2 | 26.077 | 25.681 | 26.298 | 26.019 | 0.31 | Positive |
| Sequential plate 2 | Closed | Cl7 | DNA2 | 28.15 | 27.815 | 27.793 | 27.919 | 0.2 | Positive |

| | | | | | | | | | |
|---|---|---|---|---|---|---|---|---|---|
| Sequential plate 2 | Closed | Cl8 | DNA2 | 26.177 | 25.59 | 25.975 | 25.914 | 0.3 | Positive |
| Sequential plate 2 | Closed | Cl5 | DNA3 | 28.447 | 28.423 | 28.818 | 28.562 | 0.22 | Positive |
| Sequential plate 2 | Closed | Cl6 | DNA3 | 29.605 | 29.516 | 29.653 | 29.591 | 0.07 | Positive |
| Sequential plate 2 | Closed | Cl7 | DNA3 | 29.761 | 29.72 | 29.584 | 29.688 | 0.09 | Positive |
| Sequential plate 2 | Closed | Cl8 | DNA3 | 30.73 | 29.805 | 29.983 | 30.173 | 0.49 | Positive |
| Sequential plate 2 | Open | Op5 | DNA1 | 25.115 | 25.484 | 25.277 | 25.292 | 0.19 | Positive |
| Sequential plate 2 | Open | Op6 | DNA1 | 29.211 | 28.96 | 28.984 | 29.052 | 0.14 | Positive |
| Sequential plate 2 | Open | Op7 | DNA1 | 24.676 | 24.749 | 24.73 | 24.719 | 0.04 | Positive |
| Sequential plate 2 | Open | Op8 | DNA1 | 24.452 | 24.535 | 24.532 | 24.506 | 0.05 | Positive |
| Sequential plate 2 | Open | Op5 | DNA2 | 25.931 | 25.996 | 26.203 | 26.043 | 0.14 | Positive |
| Sequential plate 2 | Open | Op6 | DNA2 | 30.479 | 30.208 | 30.504 | 30.397 | 0.16 | Positive |
| Sequential plate 2 | Open | Op7 | DNA2 | 25.702 | 25.912 | 25.812 | 25.809 | 0.11 | Positive |
| Sequential plate 2 | Open | Op8 | DNA2 | 25.659 | 25.899 | 25.904 | 25.821 | 0.14 | Positive |
| Sequential plate 2 | Open | Op5 | DNA3 | 27.21 | 27.121 | 27.266 | 27.199 | 0.07 | Positive |
| Sequential plate 2 | Open | Op6 | DNA3 | 31.158 | 31.888 | 31.395 | 31.48 | 0.37 | Positive |
| Sequential plate 2 | Open | Op7 | DNA3 | 26.626 | 26.918 | 26.846 | 26.797 | 0.15 | Positive |
| Sequential plate 2 | Open | Op8 | DNA3 | 32.433 | 33.296 | 32.022 | 32.584 | 0.65 | Positive |

***Note:*** *Ct values are shown for three technical qPCR replicates per biological filtration sample and extraction fraction. DNA1 represents the initial AL–Proteinase K extraction fraction plus TE rinse, whereas DNA2 and DNA3 represent subsequent guanidine hydrochloride residual-recovery fractions. Tank-water sequential extraction qPCR used 2 µL DNA template per reaction. Sequential samples were analyzed across two qPCR plates; therefore, plate identity is reported because copy-number conversion was performed using plate-specific standard-curve equations. Mean Ct and SD Ct were calculated from the three technical replicates for each biological sample/fraction.*

**Table S10b.** Standard-curve and negative-control Ct values for tank-water sequential qPCR plates.

| Plate ID | Reaction | Ct Replicate 1 | Ct Replicate 2 | Mean Ct | SD Ct | Status |
| --- | --- | --- | --- | --- | --- | --- |
| Sequential plate 1 | S1 | 10.813 | 11.08 | 10.946 | 0.19 | Standard |
| Sequential plate 1 | S2 | 15.655 | 16.313 | 15.984 | 0.47 | Standard |
| Sequential plate 1 | S3 | 16.962 | 17.377 | 17.17 | 0.29 | Standard |
| Sequential plate 1 | S4 | 20.578 | 20.522 | 20.55 | 0.04 | Standard |
| Sequential plate 1 | S5 | 23.774 | 24.068 | 23.921 | 0.21 | Standard |
| Sequential plate 1 | S6 | 26.462 | 27.524 | 26.993 | 0.75 | Standard |
| Sequential plate 1 | S7 | 31.455 | 31.386 | 31.42 | 0.05 | Standard |
| Sequential plate 1 | S8 | 36.173 | 36.46 | 36.316 | 0.2 | Standard |
| Sequential plate 1 | S9 | Undetermined | 34.918 | 34.918 | — | Standard |
| Sequential plate 1 | TFC2 | Undetermined | Undetermined | — | — | Tap-water filtration control |
| Sequential plate 1 | NTC | Undetermined | Undetermined | — | — | Negative control |
| Sequential plate 2 | S1 | 11.278 | 10.795 | 11.037 | 0.34 | Standard |
| Sequential plate 2 | S2 | 15.692 | 15.814 | 15.753 | 0.09 | Standard |
| Sequential plate 2 | S3 | 16.866 | 17.139 | 17.003 | 0.19 | Standard |
| Sequential plate 2 | S4 | 20.541 | 20.438 | 20.489 | 0.07 | Standard |
| Sequential plate 2 | S5 | 23.809 | 23.745 | 23.777 | 0.05 | Standard |
| Sequential plate 2 | S6 | 26.916 | 27.305 | 27.11 | 0.28 | Standard |
| Sequential plate 2 | S7 | 32.17 | 31.767 | 31.969 | 0.29 | Standard |
| Sequential plate 2 | S8 | 35.966 | Undetermined | 35.966 | — | Standard |

| | | | | | | |
|---|---|---|---|---|---|---|
| Sequential plate 2 | S9 | Undetermined | Undetermined | — | — | Standard |
| Sequential plate 2 | TFC3 | Undetermined | Undetermined | — | — | Tap-water filtration control |
| Sequential plate 2 | NTC | Undetermined | Undetermined | — | — | Negative control |

**Note:** S1–S9 represent the common carp qPCR standard-curve dilution series. TFC2 and TFC3 represent the tap-water filtration controls included on sequential plates 1 and 2, respectively. NTC represents the no-template qPCR control containing DNA-free, nuclease-free water instead of DNA template. Undetermined control reactions were classified as negative.

**Table S11.** Field-water detection summary for combined and sequential qPCR.

| Workflow | System | Positive reactions Ct ≤40 | Late reactions Ct >40 | Total reactions | Reaction-level detection rate (%) | Positive samples | Sample-level detection rate (%) |
|---|---|---|---|---|---|---|---|
| Combined extraction | Closed | 11 | 0 | 24 | 45.8 | 6/8 | 75.0 |
| Combined extraction | Open | 7 | 1 | 24 | 29.2 | 4/8 | 50.0 |
| Sequential extraction | Closed | 18 | 0 | 72 | 25.0 | 6/8 | 75.0 |
| Sequential extraction | Open | 10 | 2 | 72 | 13.9 | 5/8 | 62.5 |

***Note:*** *Reaction-level detection rates are descriptive because technical qPCR replicates from the same extract are not independent. Sample-level Fisher’s exact tests were used for closed–open comparisons. All untreated field-water qPCR reactions were undetermined; therefore, only post-inhibitor-removal results are presented in Tables S11–S13.*

**Table S12.** Raw Ct values and detection classification for field-water combined extraction qPCR.

| System | Sample | Replicate Ct values | Positive reactions Ct ≤40 | Late reactions Ct >40 | Classification |
|---|---|---|---|---|---|
| Closed | Cl1 | Undetermined, Undetermined, Undetermined | 0 | 0 | Not detected |
| Closed | Cl2 | Undetermined, Undetermined, Undetermined | 0 | 0 | Not detected |
| Closed | Cl3 | Undetermined, Undetermined, 36.790 | 1 | 0 | Positive |

| | | | | | |
|---|---|---|---|---|---|
| Closed | Cl4 | 35.242, 36.869, 36.977 | 3 | 0 | Positive |
| Closed | Cl5 | Undetermined, 36.672, 35.779 | 2 | 0 | Positive |
| Closed | Cl6 | 37.082, Undetermined, 36.784 | 2 | 0 | Positive |
| Closed | Cl7 | Undetermined, Undetermined, 38.193 | 1 | 0 | Positive |
| Closed | Cl8 | 36.784, 36.600, Undetermined | 2 | 0 | Positive |
| Open | Op1 | Undetermined, Undetermined, Undetermined | 0 | 0 | Not detected |
| Open | Op2 | Undetermined, Undetermined, Undetermined | 0 | 0 | Not detected |
| Open | Op3 | 37.162, Undetermined, 35.281 | 2 | 0 | Positive |
| Open | Op4 | 35.646, 37.206, Undetermined | 2 | 0 | Positive |
| Open | Op5 | Undetermined, Undetermined, Undetermined | 0 | 0 | Not detected |
| Open | Op6 | Undetermined, 36.728, 36.880 | 2 | 0 | Positive |
| Open | Op7 | Undetermined, Undetermined, 37.328 | 1 | 0 | Positive |
| Open | Op8 | Undetermined, Undetermined, 41.385 | 0 | 1 | Late, non-quantifiable |
| Control | TFC4 | Undetermined, Undetermined, Undetermined | 0 | 0 | Tap-water filtration control |
| Control | NTC | Undetermined, Undetermined, Undetermined | 0 | 0 | Not detected |

***Note:*** *Reactions with Ct $\leq 40$ were classified as positive. Reactions with Ct $> 40$ were classified as late, non-quantifiable amplification and were excluded from positive detection counts and copy-number summaries. Undetermined reactions were classified as not detected. Sample-level classification was positive when at least one replicate had Ct $\leq 40$.*

**Table S13.** Raw Ct values and detection classification for field-water sequential extraction samples, standard-curve reactions, tap-water filtration controls, and no-template qPCR controls

| Plate | System | Sample | Fraction/ control type | Replicate Ct values | Positive reactions Ct ≤40 | Late reactions Ct >40 | Classification |
| --- | --- | --- | --- | --- | --- | --- | --- |
| Plate 1 | Closed | Cl1 | DNA1 | 36.613, 37.539, 36.358 | 3 | 0 | Positive |
| Plate 1 | Closed | Cl1 | DNA2 | 37.605, Undetermined, Undetermined | 1 | 0 | Positive |
| Plate 1 | Closed | Cl1 | DNA3 | Undetermined, 38.578, Undetermined | 1 | 0 | Positive |
| Plate 1 | Closed | Cl2 | DNA1 | Undetermined, Undetermined, 37.829 | 1 | 0 | Positive |
| Plate 1 | Closed | Cl2 | DNA2 | Undetermined, 37.277, 37.667 | 2 | 0 | Positive |
| Plate 1 | Closed | Cl2 | DNA3 | Undetermined, Undetermined, Undetermined | 0 | 0 | Not detected |
| Plate 1 | Closed | Cl3 | DNA1 | 37.360, 37.565, Undetermined | 2 | 0 | Positive |
| Plate 1 | Closed | Cl3 | DNA2 | Undetermined, Undetermined, Undetermined | 0 | 0 | Not detected |
| Plate 1 | Closed | Cl3 | DNA3 | Undetermined, Undetermined, Undetermined | 0 | 0 | Not detected |
| Plate 1 | Closed | Cl4 | DNA1 | 39.969, 36.475, 37.932 | 3 | 0 | Positive |
| Plate 1 | Closed | Cl4 | DNA2 | Undetermined, Undetermined, Undetermined | 0 | 0 | Not detected |
| Plate 1 | Closed | Cl4 | DNA3 | Undetermined, Undetermined, Undetermined | 0 | 0 | Not detected |
| Plate 1 | Open | Op1 | DNA1 | 38.647, 37.878, 35.584 | 3 | 0 | Positive |
| Plate 1 | Open | Op1 | DNA2 | 38.587, Undetermined, Undetermined | 1 | 0 | Positive |
| Plate 1 | Open | Op1 | DNA3 | Undetermined, Undetermined, Undetermined | 0 | 0 | Not detected |
| Plate 1 | Open | Op2 | DNA1 | 37.161, Undetermined, Undetermined | 1 | 0 | Positive |
| Plate 1 | Open | Op2 | DNA2 | Undetermined, 38.797, Undetermined | 1 | 0 | Positive |
| Plate 1 | Open | Op2 | DNA3 | Undetermined, Undetermined, Undetermined | 0 | 0 | Not detected |
| Plate 1 | Open | Op3 | DNA1 | Undetermined, Undetermined, 38.688 | 1 | 0 | Positive |

| | | | | | | | |
|---|---|---|---|---|---|---|---|
| Plate 1 | Open | Op3 | DNA2 | Undetermined, Undetermined, Undetermined | 0 | 0 | Not detected |
| Plate 1 | Open | Op3 | DNA3 | Undetermined, Undetermined, Undetermined | 0 | 0 | Not detected |
| Plate 1 | Open | Op4 | DNA1 | 39.646, 39.841, Undetermined | 2 | 0 | Positive |
| Plate 1 | Open | Op4 | DNA2 | Undetermined, Undetermined, Undetermined | 0 | 0 | Not detected |
| Plate 1 | Open | Op4 | DNA3 | Undetermined, Undetermined, Undetermined | 0 | 0 | Not detected |
| Plate 1 | Standard curve | S1 | N/A | 12.449, 12.601 | N/A | N/A | Standard |
| Plate 1 | Standard curve | S2 | N/A | 18.418, 17.641 | N/A | N/A | Standard |
| Plate 1 | Standard curve | S3 | N/A | 19.066, 18.969 | N/A | N/A | Standard |
| Plate 1 | Standard curve | S4 | N/A | 22.502, 22.107 | N/A | N/A | Standard |
| Plate 1 | Standard curve | S5 | N/A | 26.144, 26.195 | N/A | N/A | Standard |
| Plate 1 | Standard curve | S6 | N/A | 29.905, 30.544 | N/A | N/A | Standard |
| Plate 1 | Standard curve | S7 | N/A | 35.830, 34.177 | N/A | N/A | Standard |
| Plate 1 | Standard curve | S8 | N/A | 35.128, Undetermined | N/A | N/A | Standard |
| Plate 1 | Control | TFC5 | Tap-water filtration control | Undetermined, Undetermined, Undetermined | 0 | 0 | Not detected |
| Plate 1 | Control | NTC | No-template qPCR control | Undetermined, Undetermined, Undetermined | 0 | 0 | Not detected |
| **Plate** | **System** | **Sample** | **Fraction/control type** | **Replicate Ct values** | **Positive reactions Ct ≤40** | **Late reactions Ct >40** | **Classification** |
| Plate 2 | Closed | Cl5 | DNA1 | 35.837, Undetermined, 34.582 | 2 | 0 | Positive |
| Plate 2 | Closed | Cl5 | DNA2 | Undetermined, Undetermined, Undetermined | 0 | 0 | Not detected |
| Plate 2 | Closed | Cl5 | DNA3 | Undetermined, Undetermined, Undetermined | 0 | 0 | Not detected |
| Plate 2 | Closed | Cl6 | DNA1 | 35.534, 36.809, 34.725 | 3 | 0 | Positive |
| Plate 2 | Closed | Cl6 | DNA2 | Undetermined, Undetermined, Undetermined | 0 | 0 | Not detected |

| | | | | | | | |
|---|---|---|---|---|---|---|---|
| Plate 2 | Closed | Cl6 | DNA3 | Undetermined, Undetermined, Undetermined | 0 | 0 | Not detected |
| Plate 2 | Closed | Cl7 | DNA1 | Undetermined, Undetermined, Undetermined | 0 | 0 | Not detected |
| Plate 2 | Closed | Cl7 | DNA2 | Undetermined, Undetermined, Undetermined | 0 | 0 | Not detected |
| Plate 2 | Closed | Cl7 | DNA3 | Undetermined, Undetermined, Undetermined | 0 | 0 | Not detected |
| Plate 2 | Closed | Cl8 | DNA1 | Undetermined, Undetermined, Undetermined | 0 | 0 | Not detected |
| Plate 2 | Closed | Cl8 | DNA2 | Undetermined, Undetermined, Undetermined | 0 | 0 | Not detected |
| Plate 2 | Closed | Cl8 | DNA3 | Undetermined, Undetermined, Undetermined | 0 | 0 | Not detected |
| Plate 2 | Open | Op5 | DNA1 | 42.459, Undetermined, Undetermined | 0 | 1 | Late, non-quantifiable |
| Plate 2 | Open | Op5 | DNA2 | Undetermined, Undetermined, Undetermined | 0 | 0 | Not detected |
| Plate 2 | Open | Op5 | DNA3 | Undetermined, Undetermined, Undetermined | 0 | 0 | Not detected |
| Plate 2 | Open | Op6 | DNA1 | Undetermined, 39.778, Undetermined | 1 | 0 | Positive |
| Plate 2 | Open | Op6 | DNA2 | Undetermined, Undetermined, Undetermined | 0 | 0 | Not detected |
| Plate 2 | Open | Op6 | DNA3 | Undetermined, Undetermined, Undetermined | 0 | 0 | Not detected |
| Plate 2 | Open | Op7 | DNA1 | Undetermined, Undetermined, Undetermined | 0 | 0 | Not detected |
| Plate 2 | Open | Op7 | DNA2 | Undetermined, Undetermined, Undetermined | 0 | 0 | Not detected |
| Plate 2 | Open | Op7 | DNA3 | Undetermined, Undetermined, Undetermined | 0 | 0 | Not detected |
| Plate 2 | Open | Op8 | DNA1 | Undetermined, 41.040, Undetermined | 0 | 1 | Late, non-quantifiable |
| Plate 2 | Open | Op8 | DNA2 | Undetermined, Undetermined, Undetermined | 0 | 0 | Not detected |
| Plate 2 | Open | Op8 | DNA3 | Undetermined, Undetermined, Undetermined | 0 | 0 | Not detected |

| | | | | | | | |
|---|---|---|---|---|---|---|---|
| Plate 2 | Standard curve | S1 | N/A | 9.712, 10.609 | N/A | N/A | Standard |
| Plate 2 | Standard curve | S2 | N/A | 13.117, 13.327 | N/A | N/A | Standard |
| Plate 2 | Standard curve | S3 | N/A | 16.456, 16.280 | N/A | N/A | Standard |
| Plate 2 | Standard curve | S4 | N/A | 20.103, 20.324, 20.567 | N/A | N/A | Standard |
| Plate 2 | Standard curve | S5 | N/A | 22.942, 23.368, 23.156 | N/A | N/A | Standard |
| Plate 2 | Standard curve | S6 | N/A | 26.493, 26.967, 26.650 | N/A | N/A | Standard |
| Plate 2 | Standard curve | S7 | N/A | 29.446, 29.953, 30.682 | N/A | N/A | Standard |
| Plate 2 | Control | TFC6 | Tap-water filtration control | Undetermined, Undetermined, Undetermined | 0 | 0 | Not detected |
| Plate 2 | Control | NTC | No-template qPCR control | Undetermined, Undetermined, Undetermined | 0 | 0 | Not detected |

***Note:*** *Reactions with Ct ≤40 were classified as positive. Reactions with Ct >40 were classified as late, non-quantifiable amplification and were excluded from positive detection counts and copy-number summaries. Undetermined reactions were classified as not detected. For sample-level detection, a sample was considered positive only if at least one replicate from any fraction had Ct ≤40.*
